# Bistable perception reveals a canonical computation in sensory processing

**DOI:** 10.64898/2026.12.04.771367

**Authors:** Alexandre Garcia-Duran, Martijn Wokke, Neus Pou-Amengual, Manuel Molano-Mazón, Alexandre Hyafil

## Abstract

Perception is thought to rely on probabilistic inference over a hierarchy of sensory representations. While lateral interactions dominate in the sensory cortices, their role in perception remains unclear. Here we propose that lateral interactions encode statistical associations between stimulus features represented at the same hierarchical level. Within a normative framework of probabilistic inference, stimulus properties modulate this lateral coupling. When the recurrent dynamics is strong enough, a bistable energy landscape emerges, giving rise to bistable perception. We test this framework using a structure-from-motion stimulus whereby stimulus-induced coupling is manipulated parametrically. As predicted, when coupling increases, perceptual reports exhibit signatures of bistability: hysteresis, longer perceptual dominance and overconfidence. Moreover, we find that strong stimulus-induced coupling is a ubiquitous feature of bistable stimuli. Together, our results suggest that lateral interactions support probabilistic inference by exploiting stimulus statistics, and that bistable perception reflects a regime in which lateral recurrent dynamics dominate perceptual processing.

## 1 Introduction

Perception builds on a hierarchical organization of cortical areas encoding increasingly complex and abstract properties, ascending subcortical structures and on to primary and higher sensory areas in the cortex (Felleman and Van Essen, 1991; Wessinger et al., 2001; DiCarlo et al., 2012). Within this framework, perception is best understood as probabilistic inference running recursively across the hierarchy of representations: at every moment, each area computes a posterior probability over plausible interpretations of the bottom-up input it receives given prior knowledge of the world (Lee and Mumford, 2003; Knill and Pouget, 2004; Kersten et al., 2004). However, sensory cortices are characterized by dense lateral connections within cortical areas, which account for approximately 80% of cortical connectivity (Markov et al., 2011). Despite their prevalence, the computational role of lateral connections in perceptual inference remains unclear.

In a probabilistic framework, lateral coupling represents statistical associations between representations (or latent variables). It can be modulated by the stimulus (or observations) for a variety of purposes: for example when these representations compete to explain the observations (*explaining away*), or when some feature of the stimulus makes it more likely that representations are aligned. We call this general phenomenon stimulus-induced coupling, and hypothesize that it represents a primary function of lateral connections in sensory areas. If lateral interactions indeed carry this stimulus-induced coupling, stimulus properties should modulate the dynamical regime of inference. When coupling is strong, perceptual representations can become self-sustaining despite constant sensory input (Wilson and Cowan, 1972; Wong and Wang, 2006). We predict that this explains the phenomenon of bistable perception.

Bistable perception occurs when a constant sensory stimulus gives rise to spontaneous alternations between mutually exclusive percepts (Leopold and Logothetis, 1999). Because the stimulus does not change, these alternations reflect internally generated neural dynamics. Existing models explain bistability using recurrent competition, adaptation, and noise, often formalized as attractor dynamics (Wilson, 2003; Moreno-Bote et al., 2007; Shpiro et al., 2009; Braun and Mattia, 2010). However, these approaches typically treat bistability as a circuit property, leaving open why only certain stimuli give rise to perceptual bistability – rather than ambiguity.

Here, we propose that bistable perception emerges when stimuli induce strong statistical coupling between features represented at the same hierarchical level. When this coupling is weak, inference converges to a single percept; when strong, lateral recurrence amplifies internally consistent interpretations, producing reverberatory dynamics that give rise to bistability. We formalize this proposal within a normative framework of probabilistic inference, and show that popular bistable stimuli correspond to the strong coupling regime. We validate the framework in a new experimental paradigm where we manipulate the level of coupling induced by the stimulus. We found that under strong stimulus-induced coupling, participants show markers of bistable perceptual dynamics: hysteresis (Hock et al., 1993), long dominance durations and bimodal confidence distributions. Our framework further predicts that strong coupling increases shared neural variability and enhances the alignment between neural activity and perceptual reports, consistent with observations in macaque area MT during bistable perception (Dodd et al., 2001; Wasmuht et al., 2019). Together, these results suggest that lateral interactions capture the world’s statistical structure to support perception, and that bistable perception emerges when stimuli strongly engage these recurrent mechanisms.

## 2 Results

### 2.1 Observations modulate the coupling between possible latent causes

Inference over the latent causes of sensory observations induces a probabilistic coupling between these causes. We illustrate this phenomenon in two everyday examples before exposing its significance for the case of perceptual inference. Our first example introduces explaining away, by which two possible causes for a stimulus compete to explain it (Wellman and Henrion, 1993; Moreno-Bote and Drugowitsch, 2015). Imagine you are in a virtual meeting, and suddenly cannot hear your colleague. Two causes are plausible: her microphone may not be working (*M*), or your headphones may be failing (*H*) (Fig. 1a). These two a priori independent events become a posteriori coupled as they compete to explain the sound loss. Conditioning on the observation *S* (“no sound”) induces a negative coupling *J* (*S*) between the two latent causes, i.e. a competition to explain the observation (it is unlikely that both causes co-occur).

**Figure 1.**
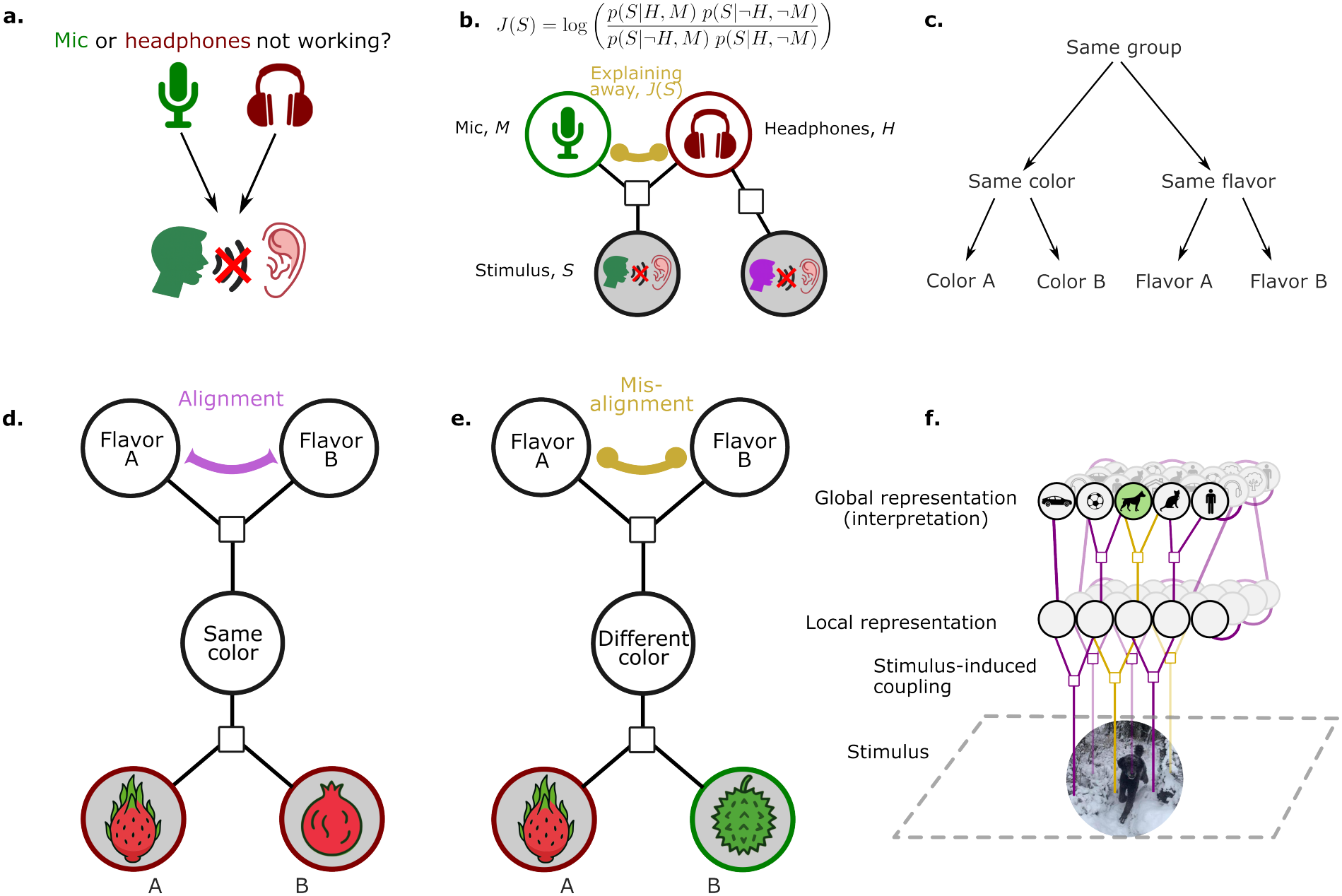
Observations modulate the coupling between possible latent causes. **a, b.** Illustration of explaining away mechanism: one observation creates negative coupling between latent variables. While the two alternative causes *H* and *M* are a priori independent (directed graph on panel a), they become coupled as both can explain the sound loss *S* (undirected graph on panel b). In the language of Probabilistic Graphical Models (PGMs) (Bishop, 2006; Koller and Friedman, 2009), this is captured by a triple interaction between the two alternative causes and the sensory observation, that is formalized when converting the causal (directed) graph illustrating the statistical relations among variables (panel a) into a factor (undirected) graph (panel b). The observation-induced coupling is measured as shown in panel b. **c**. Causal graph showing the hierarchical structure of the fruits’ properties. **d**. Alignment example when two fruits have the same color, with positive coupling. **e**. Misalignment example when two fruits have different colors, with negative coupling. **f**. Triple-wise interaction as an algorithmic motif within the hierarchical organization of the perceptual system. Through these triple-wise interactions, sensory information can modulate lateral coupling between feature representations. Feature representations provide a set of local interpretations that are then read out to yield a global representation of the environment. Photograph reproduced with permission from Terri Babers.

Our second example stems from the fact that the world is organized into classes, where objects in the same class tend to share several features. Thus, if two objects share an observed feature, they may belong to the same class and are likely to share additional properties, a principle we refer to as feature alignment (Kemp and Tenenbaum, 2009). As for explaining away, these dependencies can be represented as triple-wise interactions linking observed and latent variables. For example, when encountering two unfamiliar exotic fruits, similar appearance suggests that they belong to the same category and therefore likely share the same flavor (Fig. 1c). Observing that two fruits have the same color thus induces a positive coupling between their flavors (Fig. 1d). Conversely, observing different colors induces misalignment through negative coupling: fruits with distinct colors likely taste different (Fig. 1e).

We propose that the same type of triple-wise interactions between causes and observations is present as an algorithmic motif repeated within the sensory hierarchy (Fig. 1f). These motifs implement normative probabilistic inference under two overarching principles: i) a stimulus pattern that can be explained by two causes induces a competition (negative coupling) between them (explaining away); ii) the world is organized into classes and objects belonging to the same class tend to share properties (feature alignment). In our framework, lateral interactions provide a natural substrate for implementing the probabilistic associations between features represented at the same hierarchical level (Fig. 1f).

One important corollary of our proposal is that sensory information can modulate the overall coupling between local interpretations, changing the dynamical regime of sensory circuits. When stimulus-induced coupling is strong, lateral interactions can sustain mutually reinforcing and suppressing activity patterns over time, generating reverberatory dynamics (circular inference (Leptourgos et al., 2020)), giving rise to multistability. Therefore, our framework provides a normative explanation for why certain specific stimuli yield bistable perception (Leopold and Logothetis, 1999): bistable perception emerges when a stimulus triggers strong reverberations through stimulus-induced coupling, driving the dynamics of perception into a bistable regime.

### 2.2 A probabilistic framework for the emergence of bistable perception

In bistable perception, a single, unchanging stimulus, is perceived in two distinct, alternating and mutually exclusive ways (Leopold and Logothetis, 1999). We illustrate our framework with a canonical bistable stimulus: the Necker cube (Fig. 2a). While viewing the Necker cube, perception alternates spontaneously between interpreting the lower-left or the upper-right square as its front side (Necker, 1832). In our framework, the brain combines the knowledge of the structure of the world and the sensory evidence to compute the posterior *p*(*x*|*s*). In the Necker cube, reconstructing the 3D structure formed by the 8 vertices from the 2D image *s* requires inferring the depth *x*_*i*_ of each vertex *i* (*x*_*i*_ = 1 → front, *x*_*i*_ = −1 → back), i.e. estimating the posterior probability *p*(*x*_*i*_|*s*) that each node is in the back or front. This can be captured by a binary PGM or Markov Random Field (Geman and Geman, 1984; Gershman et al., 2012).

**Figure 2.**
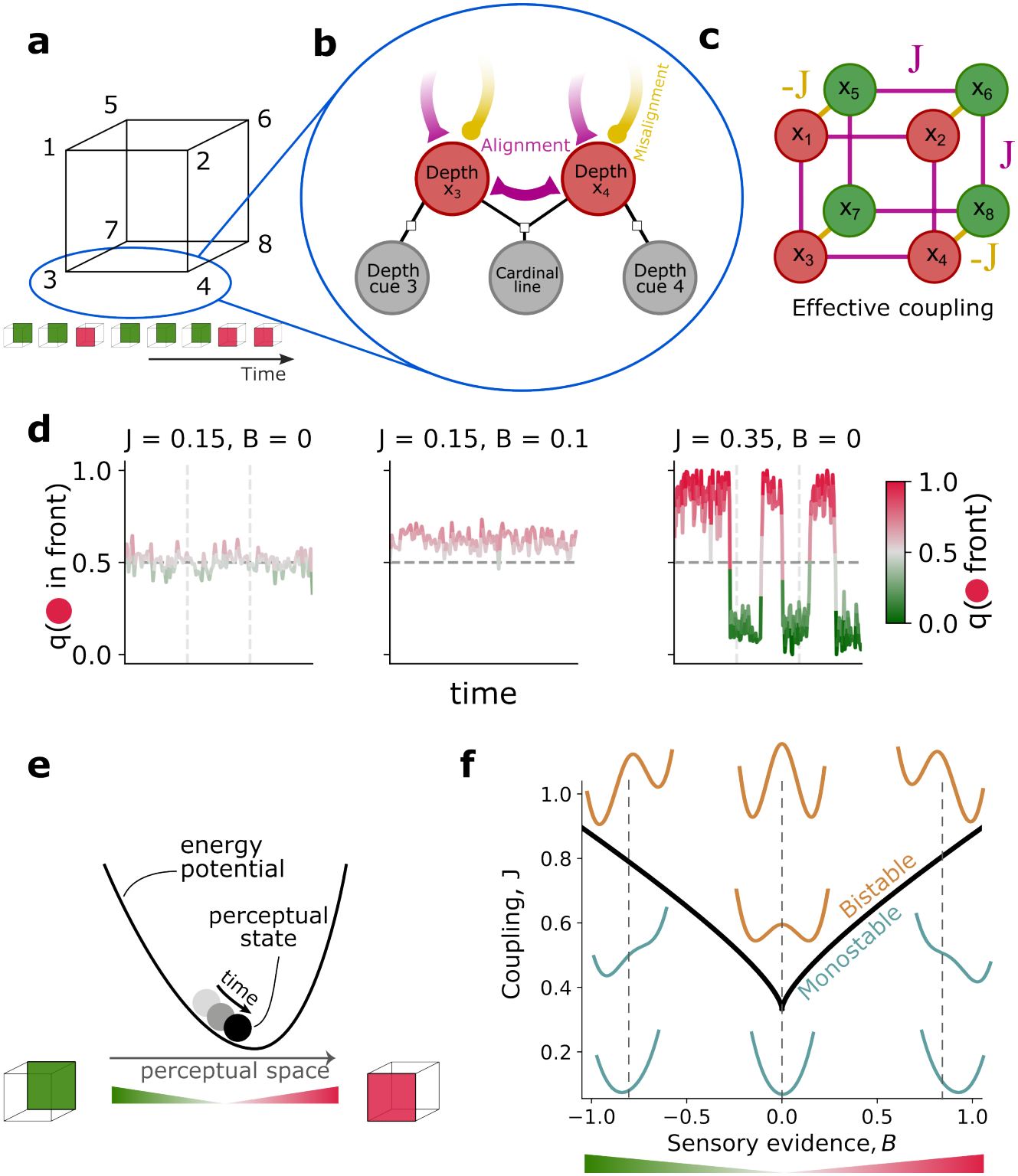
Predicted behavioral signatures of bistable perception. **a.**The Necker cube yields alternations over time of perception where either the lower-left or upper-right square is seen on front (“red” and “green” percepts, respectively). These percepts correspond to certain inferred values of depth *x*_*i*_ for vertices *i* = 1, ..8. Following natural scene statistics, vertices connected through cardinal lines are more likely to share depth. **b**. Factorial graph of the local interactions. Gray circles refer to the stimulus *s* (i.e. observations), while red circles refer to latent variables. Cardinal lines modulate the coupling, through alignment or misalignment, whereas depth cue modulates the sensory evidence for each interpretation of a vertex. **c**. The full 8-dimensional system. Purple and yellow edges represent respectively positive and negative stimulus-induced coupling. **d**. Example dynamics with different values of *J* (*s*) and *B*(*s*): no stimulus evidence (*B*(*s*) = 0) with low coupling (left); medium evidence with low coupling (middle); no stimulus evidence with strong coupling (right). Bistability emerges when the coupling is larger than a critical value *J*\*, with *J*\* = 1*/N* in the absence of sensory evidence. **e**. Perception evolving in an energy landscape *V* (*q*). **f**. Potential *V* (*q*) depending on *J* (*s*) and *B*(*s*). The black line represents the critical coupling *J*\*.

The joint posterior distribution for each 3D configuration is

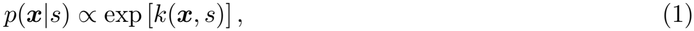

with ***x*** = (*x*_1_, …, *x*_8_), *s* the stimulus and

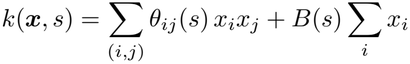

the negative energy of each configuration ***x***. *θ*(*s*) is the connectivity matrix modulated by the stimulus, representing the stimulus-induced coupling. It reflects the statistical regularities of natural scenes: vertices connected by horizontal or vertical edges (e.g. in trees or windows) are likely to lie at the same depth, and are therefore assigned positive couplings *θ*_*ij*_(*s*) = *J* (*s*) *>* 0 (*alignment*). In contrast, vertices connected diagonally are more likely to lie at different depths and are assigned negative couplings *θ*_*ij*_(*s*) = −*J* (*s*) (*misalignment*; Fig. 2b-c). Here, cardinal/diagonal lines and same depth would correspond to e.g. “same/different color” or “same/different flavor” in the fruit example (Fig. 1d-e). The other parameter, *B*(*s*), encodes the sensory evidence towards one interpretation or the other (e.g. provided by shades or disparity cues).

As proposed by others (Lee and Mumford, 2003; Pitkow and Angelaki, 2017; Parr et al., 2019), we assume that sensory areas implement inference algorithms that spread information locally until converging to a coherent view of the environment, represented by a set of approximate marginal posteriors *q*(*x*_*i*_) ≈ *p*(*x*_*i*_|*s*). Here we apply Mean Field (MF) inference (Pearl, 1988; Bishop, 2006). Other approximate inference algorithms, such as Belief Propagation (Pearl, 1986) and Gibbs Sampling (Geman and Geman, 1984) yielded similar results. MF can be implemented with a stochastic recurrent neural network (Zheng et al., 2020), where each unit encodes an approximate marginal *q*_*i*_(*t*) ≈ *q*(*x*_*i*_ = 1). The dynamics of such units evolves according to

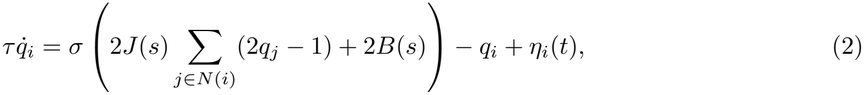

where *η*_*i*_(*t*) is inferential noise, *N* (*i*) the neighbors of node *i*, and *σ*(*z*) is the logistic function (see Methods). Exploiting the symmetry of the *N*-regular graph (each node has *N* = 3 neighbors), the dynamics of the original 8D system collapse onto a 1D manifold following (see Methods; Fig. 2d; Supplementary Fig. S1):

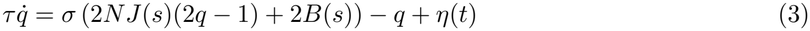

where *q* represents the posterior associated with one of the two global interpretations of the stimulus, mapping directly onto perceptual confidence (Geurts et al., 2022). Thus the dynamics of *q*(*t*) describe fluctuations in percept across time (Fig. 2d), evolving within an energy landscape *V* (*q*) (Moreno-Bote et al., 2007), 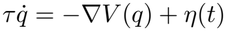 (Fig. 2e), obtained by integrating the deterministic component of the equation. The local minima of this landscape correspond to stable perceptual interpretations, and the value of *q* at these minima reflects the global percept along with its associated perceptual confidence. Crucially, the shape of the landscape is controlled by the coupling strength *J* (*s*): weak coupling yields a single minimum (monostable regime), whereas sufficiently strong coupling produces a double-well potential (bistable regime; Fig. 2f). Sensory evidence *B*(*s*) tilts the landscape, biasing perception towards one interpretation. In the monostable regime, the percept wanders around the single attractor point set by stimulus evidence *B*(*s*): low evidence generates ambiguous perception (i.e. *q*(*t*) ≈ 0.5), while strong evidence pushes the perception towards the corresponding side. In the bistable regime, the percept gets stuck in one of the attractor states (corresponding to one clear interpretation), and transitions to the other interpretation when internal noise drives an escape from the attractor basin. This captures the phenomenology of bistable perception with alternations of periods where a single interpretation dominates (Moreno-Bote et al., 2007). Our model also reproduces lawful relationships between sensory evidence *B*(*s*) and dominance behavior known as the Levelt’s laws (Levelt, 1965; Brascamp et al., 2015) (Supplementary Fig. S2).

Therefore, in our framework, a double-well energy landscape appears naturally for the Necker cube under the assumption that the lateral connectivity performs probabilistic inference through stimulus-induced coupling.

### 2.3 Controlling independently stimulus-induced coupling and sensory evidence in visual stimuli

Our framework predicts that stimuli that induce strong coupling should be associated with behavioral signatures of bistability. To test this, we designed a class of stimuli *s* where we can independently manipulate the coupling between features *J* (*s*) and the stimulus evidence *B*(*s*) (Fig. 2f). We started from a classic structure-from-motion stimulus known to generate bistable perception of a cylinder rotating in either clockwise or anti-clockwise along a vertical axis (Bradley et al., 1998) (Fig. 3a, left; Supplementary Video 1). This stimulus is composed of red and green dots moving in opposite directions and faster near the vertical midline of the display. Our framework explains bistability as a motion-depth alignment phenomenon: neighboring dots with similar velocities are more likely to belong to the same moving surface and therefore to share the same depth. In other words, when velocities are locally coherent, they strengthen effective coupling between local depth representations. Importantly, in our paradigm, participants are not directly asked about their direction of the cylinder. Instead, they report which set of dots (green or red) they perceive in front.

**Figure 3.**
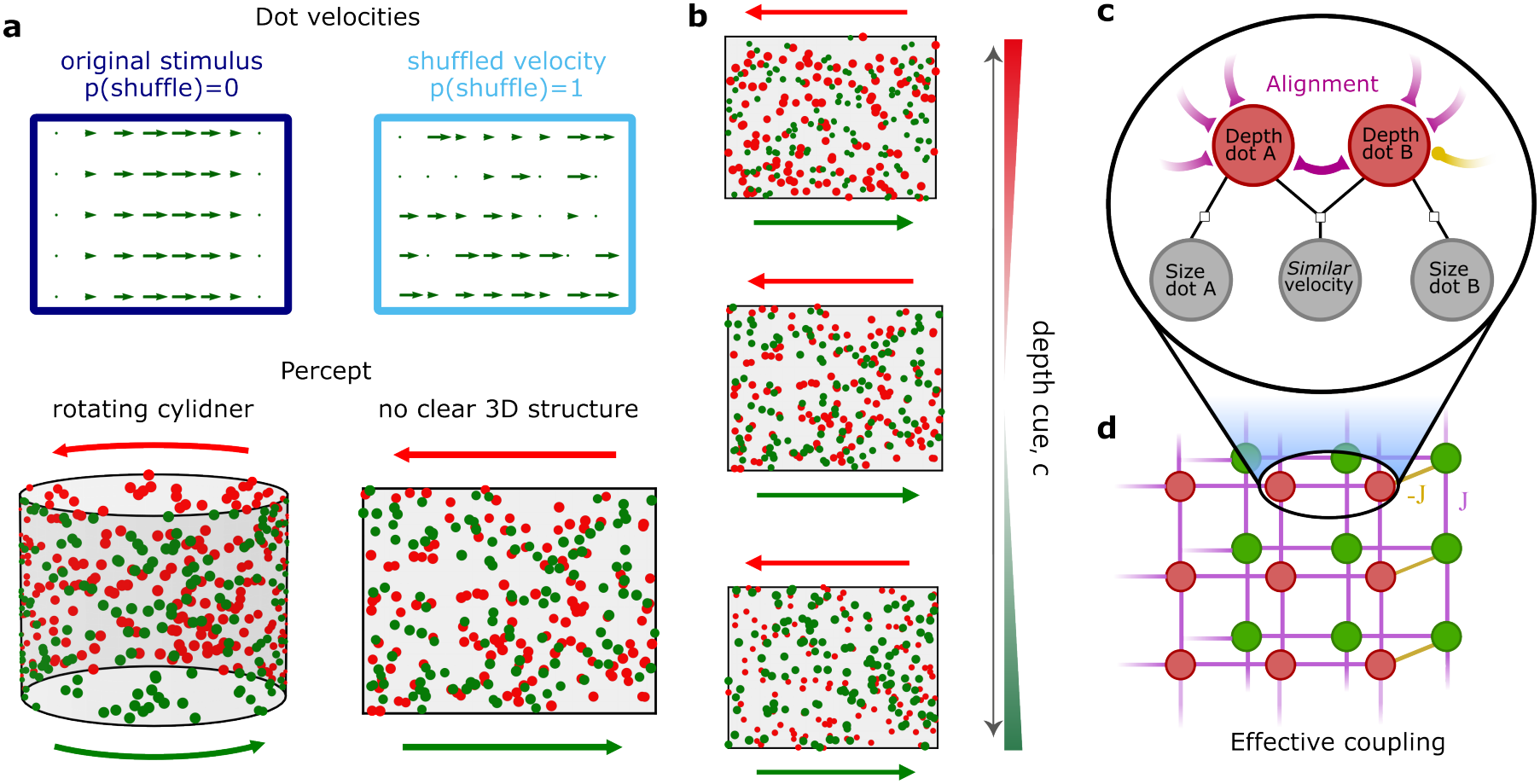
Modulating stimulus-induced coupling and sensory evidence in a class of motion stimuli. a. Top: velocity fields corresponding to original rotating cylinder stimulus or fully shuffled stimulus, corresponding to extreme values of the shuffling parameter *p*(*shuffle*). Bottom: Illustrations of induced percept. Left: Structure-From-Motion (bistable rotating-cylinder). Right: Random Dot Kinematogram (RDK). Lines are only for illustration purposes, and were not shown to the participants. **b**. Stimulus evidence *c* is parametrized by changes in mean relative size of green vs. red dots: larger dots are more likely to be perceived as being in the foreground. **c**. Local structure of the PGM. Dots of the same color moving with similar velocities are positively coupled, reflecting a higher probability of belonging to the same surface (alignment), whereas dots of different colors and opposing motion directions are negatively coupled, reflecting a higher probability of belonging to different surfaces (misalignment). The experimental variables *p*(shuffle) and *c* are linearly mapped onto the model variables *J* (*s*) and *B*(*s*), respectively *B*(*s*) = *B*_1_ *c*(*s*) + *B*_0_ and *J* (*s*) = *J*_1_ (1 *− p*(shuffle)) + *J*_0_, where *J*_1_ and *B*_1_ are the stimulus-induced coupling and sensory evidence, respectively. *J*_0_ and *B*_0_ correspond to the baseline coupling and perceptual bias. **d**. PGM of the cylinder, corresponding to an *N*-regular graph with *N* = 4. Dots with similar velocity are more likely to share depth (alignment), dots with different velocities are more likely to be at different depths (misalignment).

To directly manipulate the stimulus-induced coupling, we parametrically disrupted the statistical structure of the stimulus by shuffling the velocities of a proportion *p*(shuffle) of dots. When the proportion is large, the stimulus resembles a random-dot motion display (Fig. 3a, right; Supplementary Video 2). We also manipulated the relative size of red and green dots (depth cue, *c*), providing sensory evidence towards red or green dots being perceived in front (Fig. 3b; Supplementary Videos 3 and 4). The two stimulus manipulations (shuffling and dot size) independently modulate the coupling strength *J* (*s*) and stimulus evidence *B*(*s*), respectively. These dependencies are formalized in a model (Fig. 3c,d) where latent variables represent the depths of individual dots. In the rotating cylinder, the matrix of connections is *N*-regular as in the Necker cube, with *N* = 4. Thus the inference process follows the same one-dimensional dynamics as described previously (Eq. 3).

### 2.4 Stimulus-induced coupling modulates transitions between percepts

We tested whether the reduction of stimulus-induced coupling in shuffled-velocity stimuli diminished behavioral signatures of perceptual bistability, as expected by our framework. In Experiment 1 (*n* = 35), participants viewed long stimulus sequences (*T* = 26 s) and continuously reported which color was perceived as being in front using left/right key presses (Fig. 4a). In two-thirds of the trials, sensory evidence varied periodically, linearly alternating between evidence towards green or red dots in front (Fig. 4a). A stimulus sequence covered either one or two cycles.

**Figure 4.**
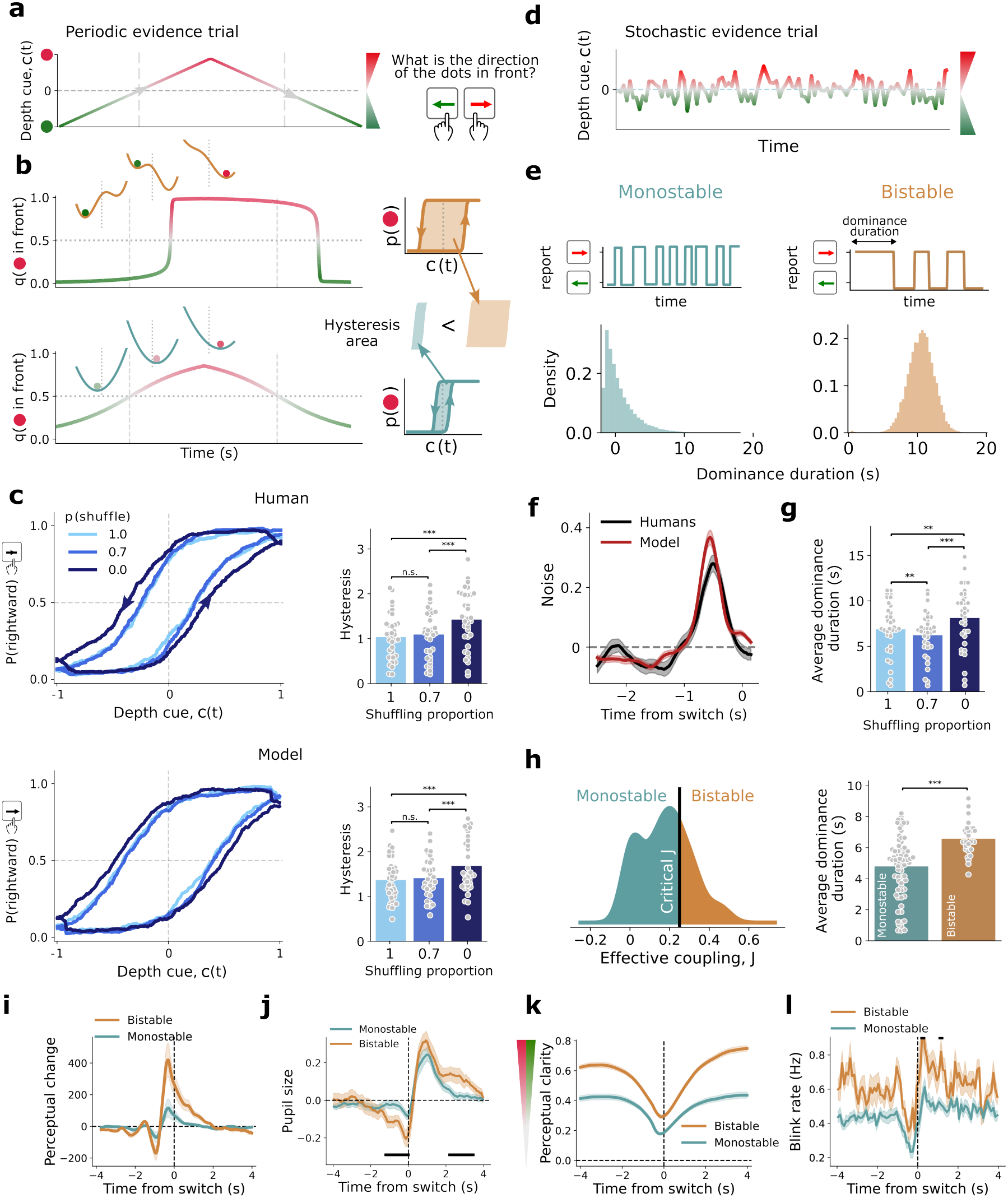
Hysteresis and long dominance durations in the bistable regime. a. In experiment 1, participants (*n* = 35) continuously reported which dots they saw in front with keypresses. Left: Dynamics of depth cue within a single trial, for periodic evidence. Arrows indicate ascending and descending phases. **b**. Top: dynamics of *q*(*t*) in the bistable regime (*J* = 0.4) with no inferential noise. Bottom: *q*(*t*) in the monostable regime (*J* = 0.1). Right: probability of reporting red in front (corresponding to *q*(*t*) *>* 0.5) vs. the depth cue *c*(*t*), averaged across 200 trials simulated with inferential noise. **c**. Proportion of responses with rightward moving dots reported in front against sensory evidence *c*(*t*), for ascending and descending parts of the trial (see arrows in panel **a**). Top: human participants, averaged over participants. Bottom: simulated model, using parameter fits from participants. Bars: hysteresis amplitude computed as the area between the two curves. Points represent individual subjects. **d**. Dynamics of depth cue within a single stochastic evidence trial. **e**. Predicted dominance duration distributions for trials categorized as following monostable (left) and bistable (right) regimes according to the model. **f**. Psychophysical kernels from participants and model, i.e. average stochastic evidence aligned at perceptual switch. **g**. Average dominance duration against the shuffling parameter in stochastic evidence trials. **h**. Left: Regime classification diagram. Density of effective coupling *J* = *J*_1_(1 *− p*(shuffle)) + *J*_0_ across trials and participants, corresponding to fitted parameters *J*_0_ and *J*_1_. Trials with *J > J*\* = 0.25 were classified as bistable, monostable otherwise. Right: Average dominance duration for regime. **i**. Average perceptual change averaged across simulated trials, for trials categorized as monostable or bistable. Perceptual change was defined as the absolute difference in *q* in a 0.25 *s* interval, normalized to the distance between decision threshold bounds. **j**. Average pupil size across participants, aligned at the time of switch, conditioning on predicted regime. Horizontal bars indicate significant difference between the two regimes (Welch t-test between the two conditions, *p <* 0.05). The dilation that follows each switch is, following (Brascamp et al., 2021), time-locked to the behavioral report rather than to the perceptual change itself. **k**. Average perceptual clarity, averaged across simulated trials, for trials categorized as monostable or bistable. Perceptual clarity was defined as the absolute confidence |2*q*(*t*) *−* 1|. **l**. Average blink rate across participants, aligned at the time of switch, conditioning on predicted regime. Horizontal bars indicate significant difference between the two regimes (Welch t-test between the two conditions, *p <* 0.05). Asterisks in all panels indicate significance from paired *t*-test in c, and g, Welch’s *t*-test *p*-value in h, ^*^: *p <* 0.05, ^**^: *p <* 0.01, ^***^: *p <* 0.001.

In the bistable regime, the perceived interpretation can persist longer after sensory evidence favors the alternative interpretation, giving rise to hysteresis (Hock et al., 1993; Chambers and Pressnitzer, 2014). This happens because the system remains trapped in one attractor even when the evidence favors the opposite interpretation. It usually switches only once stimulus evidence is strong enough to weaken

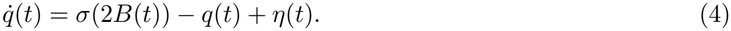

and eventually eliminate the original attractor (Fig. 4b top). In contrast, in the monostable regime, the percept closely tracks the stimulus evidence over time (Fig. 4b bottom). Indeed, when coupling *J* (*s*) is absent, the dynamics reduce to a leaky integrator of sensory evidence:

We thus expect a stronger hysteresis in the bistable than monostable regime. Indeed, the pattern of reported depth did not follow the same path during ascending and descending phases, revealing a hysteresis effect. Furthermore, the degree of hysteresis scaled with the shuffling proportion (Linear Mixed Model (LMM) slope: *β* = −0.403 ± 0.071, *p* = 1.6 × 10^*−*8^; Fig. 4c, top). This phenomenon is evident in both one and two cycle conditions, as confirmed by the evolution of switch rate over time (Supplementary Fig. S3c).

We fitted the model’s parameters directly to each participant response pattern using maximum likelihood estimation (Shinn et al., 2020). The parameters included the linear mapping from depth cue *c* to sensory evidence *B*(*s*) and from shuffling proportion to coupling *J* (*s*), as well as the amplitude of inferential noise *σ* and the response switch boundary *γ*. Model fits confirmed that stronger coupling produced stronger hysteresis, and reproduced the response statistics of participants (Fig. 4c, bottom; Supplementary Fig. S4). The fitted parameter *J*_1_ mapping *p*(*shuffle*) onto *J* (*s*) was significantly greater than 0 (*t*-test, *p* = 3.72 · 10^*−*6^), confirming that stimulus-induced coupling decreases with velocity shuffling. Moreover, formal model comparison favored this model over a null model where *J* (s) does not depend on the stimulus, i.e. *J*_1_ = 0 (Supplementary Fig. S4d).

In the remaining third of the trials, the depth cue varied stochastically with zero mean (Fig. 4d). In the bistable regime, the double-well potential creates a barrier for transitions from one percept to the other, and so we expect longer dominance durations than in the monostable regime (Fig. 4e). Report switches in stochastic evidence trials were partially driven by fluctuations in sensory evidence (Fig. 4f). The model fitted to each participant reports in periodic-stimulus trials nicely captured the time course of the evidence fluctuations preceding switches in stochastic-evidence trials (psychophysical kernel; Fig. 4f). Predicted and observed kernel peaks were also correlated across participants (*r* = 0.38, *p* = 0.02; Supplementary Fig. S5c-d). Crucially, dominance durations decrease systematically as the shuffling proportion increases (LMM slope: *β* = −0.869 ± 0.208, *p* = 3 × 10^*−*5^; Fig. 4g). This suggests that when stimulus-induced coupling is reduced, the energy landscape of perception transitions from a double well to a single well potential, as predicted by our framework. We confirmed this by classifying the dynamical regime in each trial as bistable or monostable based on the shuffling proportion and participant parameters fitted in periodic stimulus trials (Fig. 4h, left). As predicted, dominance durations were significantly larger in bistable than in monostable trials (Mann-Whitney U-test *p* = 8.98 · 10^*−*8^, Fig. 4h, right; Supplementary Fig. S6a). Therefore, our results suggest that stimulus statistics, here the alignment between neighboring features, modulate effective coupling, thus impacting both hysteresis and dominance durations.

We next investigated whether monostable and bistable regimes could be reflected in patterns of gaze and phasic pupillary responses, as implicit markers of perceptual states (Brascamp et al., 2021). In bistable stimuli, perceptual switches are accompanied by a transient pupil constriction linked to the perceptual change itself (de Hollander et al., 2018; Nakano et al., 2021; Brascamp et al., 2021). In our framework, perceptual changes prior to a reported switch are larger in the bistable regime (where they correspond to a jump from one attractor to the other) than in the monostable regime (where the percept wanders around the single moving attractor; Fig. 4i). We thus expected larger pupil constriction in perceptual transitions under conditions associated with the bistable regime. Indeed, the magnitude of the constriction decreased systematically with the shuffling proportion, i.e. as stimulus-induced coupling weakened (paired *t*-test between maximum and minimum shuffling conditions *p* = 0.033; Supplementary Fig. S7a, e). The difference was larger when contrasting trials classified as bistable or monostable based on model fits (Mann-Whitney U-test *p* = 0.00672; Fig. 4j; Supplementary Fig. S7e). Moreover, pupil constriction correlated with behavioral measures of perceptual stability, including hysteresis width and dominance duration (Supplementary Fig. S7b-c).

We finally looked at the blink rate, which decreases when attention demand increases (Holland and Tarlow, 1972; Hicheur et al., 2013; Gao et al., 2015; Bachurina and Arsalidou, 2022; Murali and Handel, 2024). In our paradigm, attentional demand should decrease for clearer percepts. Our framework predicts higher perceptual clarity |2*q*(*t*) − 1| in the bistable regime (Fig. 4k). Indeed, the baseline blink rate was larger in the bistable than in the monostable regime (Fig. 4l; Supplementary Fig. S7d,f). These rates also underwent a dip at each perceptual switch, consistent with a transient reduction in perceptual clarity.

Together, these results indicate that eye movements and pupil dynamics provide convergent physiological markers of perceptual transitions and stability. Their dependence on shuffling proportion supports the view that stimulus properties alter the dynamical regime of perception, as predicted by our Bayesian framework.

### 2.5 Stimulus-induced coupling generates overconfidence

We next tested a second prediction of the framework: strong stimulus-induced coupling should push confidence towards the extremes, regardless of evidence. In Experiment 2, trials consisted of a short presentation (*T* = 1s) of the rotating-cylinder stimulus. The stimulus parameters (shuffling and depth cue) were fixed within each trial. After viewing the stimulus, participants (*n* = 32) reported whether they perceived the green or the red dots in the foreground (as in the previous experiment) along with their confidence (Fig. 5a). Perceptual confidence (or clarity) can be interpreted as a direct behavioral report of the posterior associated with the perceived interpretation *q*(*t*) (Geurts et al., 2022). In our framework, the posterior *q* under constant sensory evidence (i.e. *B*(*t*) = *B*) follows a stationary distribution given by the Boltzmann distribution (see Methods and Supplementary Material):

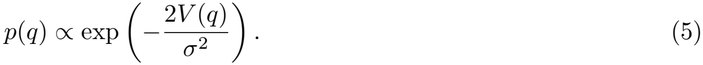

**Figure 5.**
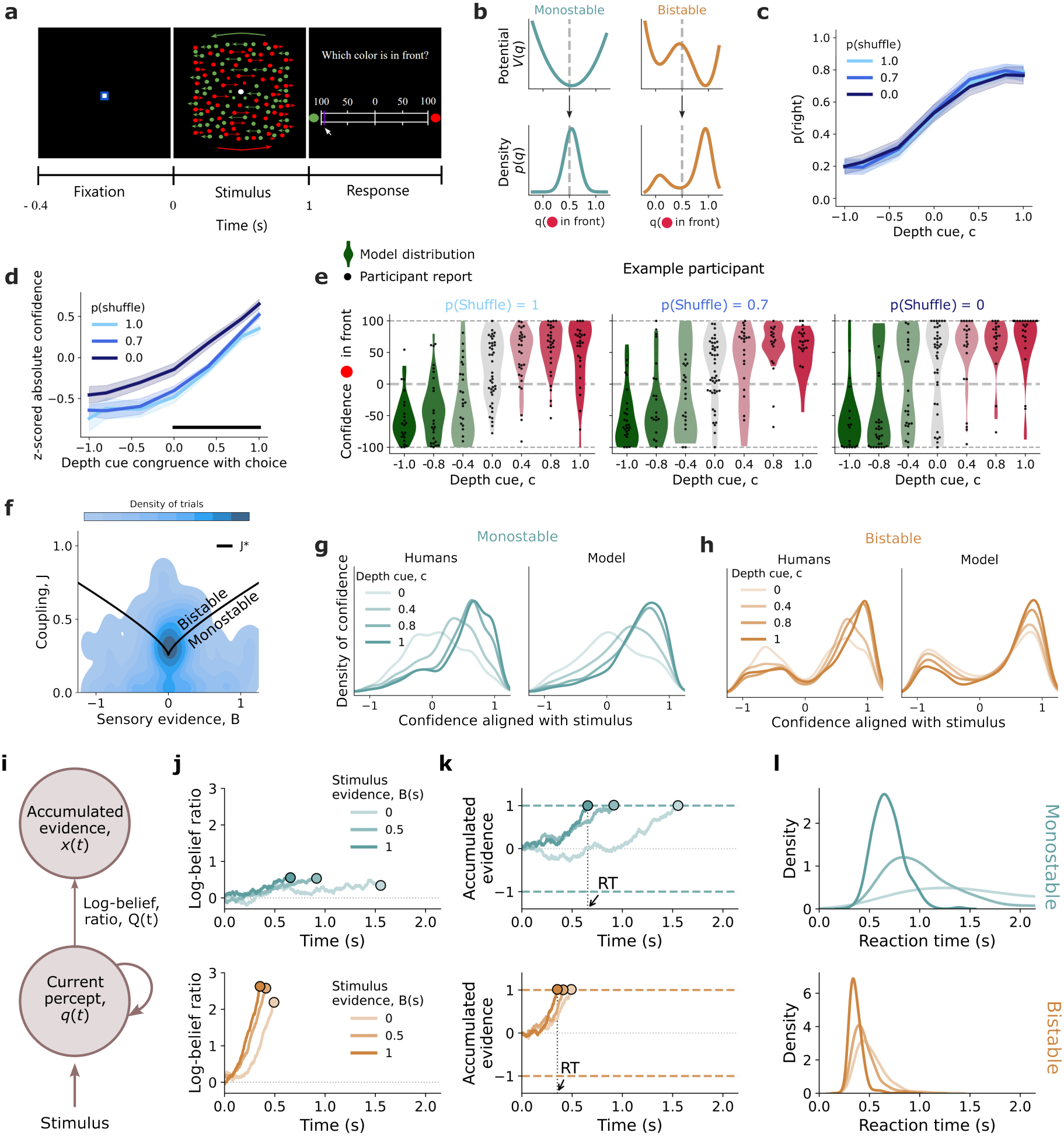
Strong stimulus-induced coupling is associated with overconfidence and fast reaction times. a. Trial structure in experiment 2. To start the trial, subjects needed to fixate for 400ms. Then, the stimulus was presented for 1s, after which the subjects responded in a sliding bar both the color they perceived in front and their confidence. **b**. Top: example potentials for monostable (*J* = 0.1) and bistable (*J* = 0.38) regimes. *B* = 0.05. Bottom: corresponding Boltzmann distributions *p*(*q*) for the associated percepts. **c**. Proportion of right choices (psychometric curve) depending on depth cue *c*; conditioned on *p*(shuffle). **d**. Z-scored absolute confidence depending on the depth cue, conditioned on *p*(shuffle). Bar indicates paired *t*-test *p <* 0.01 between data from *p*(shuffle) = 0 and 1 (only performed when depth cue congruence *≥* 0). Depth cue is signed by congruence with choice, with positive values indicating congruent values, i.e. correct choices. **e**. Example participant confidence reports depending on depth cue, *c*; for different values of *p*(shuffle). Dots correspond to the participant reports from individual trials, violins correspond to the distributions predicted by the model fits. Note the bimodality of reports for low values of depth cue in the no-shuffle condition only. **f**. Classification of individual trials into bistable or monostable regime depending on *J* and *B* parameters fitted to participants. **g-h** Confidence distributions for the monostable (**g**.) and bistable (**h**.) trials, depending on the depth cue. Left: participant data, Right: model. **i**. Cartoon of hierarchical model of inference and accumulation of evidence. **j-l**. Top and bottom rows correspond to monostable and bistable trials, respectively. Inference (**j**.) and accumulation of evidence (**k**.) for example trials. The grading indicate the 3 levels of sensory evidence *B*(*s*). Dots indicate the time at which the accumulated evidence reaches the bound, which determines the reaction time (RT). **l**. Distribution of reaction times for the different values of sensory evidence.

Thus, the model predicts that bistable potentials will lead to bimodal distributions of confidence, whereas monostable potentials will yield unimodal distributions (Fig. 5b). Bimodality implies that the percept is always pushed towards one of the two extremes *q*(*t*) ≈ 0 or *q*(*t*) ≈ 1, independently of stimulus strength |*B*(*s*)|, hence leading to overconfidence: even when the stimulus is fully ambiguous, one interpretation is perceived clearly. In contrast, monostable landscapes yield unimodal confidence distributions that track sensory evidence. In this regime, ambiguous stimuli are associated with low perceptual confidence, clear stimuli with high perceptual confidence (Maniscalco et al., 2016). Therefore, the shuffling manipulation should decrease overall confidence score by moving the dynamics of perception towards the monostable regime.

Depth cue affected the average response side of participant reports (LMM slope: *β* = 0.66 ± 0.07, *p* = 4.1 × 10^*−*22^), but *p*(shuffle) did not (LMM slope: *β* = 0.009 ± 0.026, *p* = 0.72; Fig. 5c). However, as predicted, subjects reported higher absolute confidence for lower shuffling (LMM slope: *β* = −0.078±0.021, *p* = 2.1 × 10^*−*4^; Fig. 5d). We fitted the model to the confidence reports from each participant. The fitted model nicely reproduced the variability of confidence reports for each participant (Fig. 5e, Supplementary Fig. S8).

We next tested the model by comparing confidence report distributions separately for trials labeled monostable or bistable (similarly to Experiment 1; Fig. 5f). Monostable trials were associated with unimodal confidence distributions that shift smoothly with the depth cues (Fig. 5g). By contrast, bistable trials yielded bimodal distributions (Fig. 5h), where depth cues modulate the relative height of the two modes rather than their location. This matches the pattern predicted by the model. We quantified these effects using Sarle’s bimodal coefficient (Pfister et al. (2013); see Methods) for each shuffling condition in completely ambiguous stimuli (i.e. depth cue *c* = 0). Values of this metric above 5*/*9 indicate that the underlying distribution is most likely bimodal. This coefficient exceeded this threshold only in the no-shuffling condition, when stimulus-induced coupling is maximum according to our framework, and decreases with shuffling (Supplementary Fig. S8e).

Beyond explicit reports, reaction times have been taken as implicit markers of perceptual confidence (Kiani et al., 2014; Urai et al., 2017). Reaction times typically scale inversely with evidence strength (Ratcliff and Rouder, 1998; Palmer et al., 2005). Interestingly, reaction times for bistable stimuli such as the rotating cylinder are usually shorter and less sensitive to sensory evidence (Takei and Nishida, 2010; Rangotis et al., 2024). Our framework accounts for this peculiarity. We assumed that reaction times and choices are driven by an accumulation-to-bound process receiving the instantaneous log-belief ratio *Q*(*t*) = log(*q*(*t*)*/*(1 − *q*(*t*))) as input (Bogacz et al., 2006) (Fig. 5i, j). For strong coupling (i.e. bistable) regime, (Fig. 5j, bottom), *Q*(*t*) saturates quickly regardless of the sensory evidence *B*(*s*) so the accumulation-to-bound process is fast and largely insensitive to *B*(*s*) (Fig. 5k,l). In the weak-coupling (monostable) regime, corresponding to typical stimuli used in perceptual decision-making experiments, *Q*(*t*) is more dependent on sensory evidence (Fig. 5j, top), so reaction times are longer in general and in particular for low evidence stimuli (Fig. 5k,l).

In summary, coupling between features shapes perceptual confidence: strong coupling leads to bistable perception and fast, overconfident reports, whereas weak coupling leads to monostable perception in which confidence tracks the sensory evidence.

### 2.6 Stimulus-induced coupling modulates neural dynamics in area MT

Previously, we validated our probabilistic framework on a wealth of behavioral and physiological measures. We now seek to relate the framework to a possible neural substrate. We show that the triple-wise interactions required for stimulus-induced coupling can be implemented in a simple Recurrent Neural Network (RNN), where each latent variable is mapped onto a RNN unit (see Methods) (Zheng et al., 2020). The inference algorithm is embedded within the network dynamics: the firing rate *r*_*i*_ of each latent unit is proportional to the posterior *q*_*i*_ of the latent variable it represents. We included added auxiliary units *u*_*ij*_ to capture triple-wise connections between a stimulus feature and two latents*x*_*i*_ and *x*_*j*_: stimulus features providing sensory evidence project to latent units, while stimulus features that change coupling project to auxiliary neurons (Supplementary Fig. S10a; See Methods and Supplementary Material). Crucially, the effective coupling arises from the interplay between the fixed connectivity and the sensory input (Fig. 6a; Supplementary Fig. S10; See Methods and Supplementary Material). The same network can settle into different dynamical regimes depending only on the input it receives (Mastrogiuseppe and Ostojic, 2018). We presented the RNN with two types of moving-dot stimuli: the rotating cylinder (structure-from-motion) or a random-dot kinematogram. The similarity of the neighboring dot velocity provided an input that switched the dynamical regime of the RNN to either monostability or bistability (Fig. 6b-c). As a result, the rotating cylinder was associated with bistable regime (Fig. 6b, right), whereas the random-dot kinematogram drove it into monostable regime (Fig. 6b, left). This network also exhibited overconfidence reports for the rotating cylinder only (Fig. 6c).

**Figure 6.**
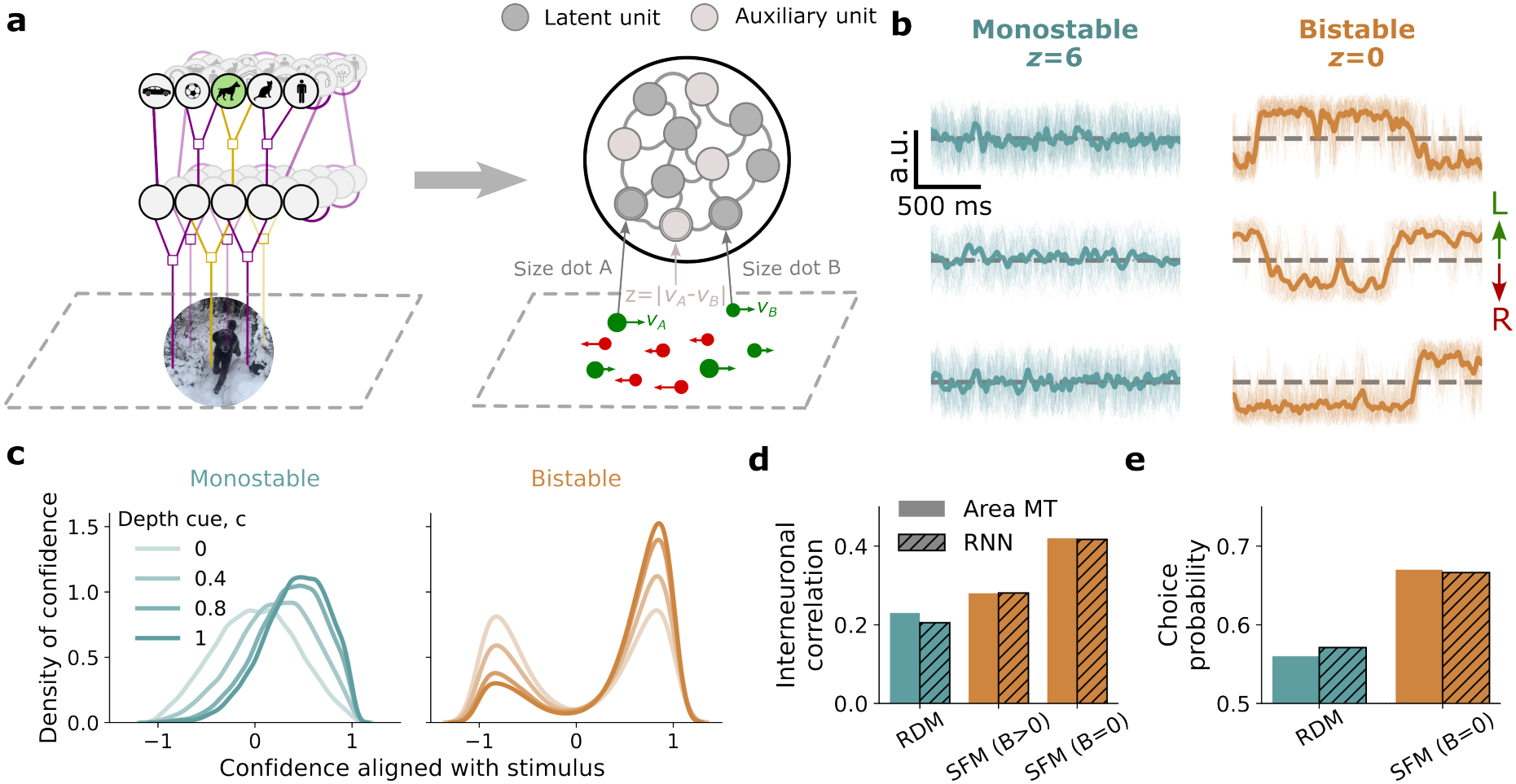
Stimulus-induced coupling shapes noise-correlation and choice probabilities. a. Probabilistic inference on a binary PGM with triplewise interactions can be implemented in a RNN with latent units (whose activity represent the posterior for the corresponding latent variable, i.e. *r*_*i*_ *≈ q*(*x*_*i*_)) and auxiliary units. Size of each dot acts as depth cue *c* to the corresponding latent unit, whereas velocity dissimilarity between neighboring dots (for dots *A, B, z* = |*v*_*A*_ *− v*_*B*_|) feeds the auxiliary units connecting their latents. **b**. Simulation showing z-scored time traces of single neuron (dark) and neighbor activity (light). Each panel corresponds to an example trial. Neighbor activity is taken as the sum activity over neighboring units. Left: stimulus *z* = 6 (monostable). Right: stimulus *z* = 0 (bistable). **c**. Distribution of neural activity for different depth cues *c*, using *z* = 0 (bistable) and *z* = 6 (monostable) conditions (*n* = 50, at *t* = 100 s, across 200 trials). **d**. Correlation between activity in single units and neighboring units across trials, averaged across neurons. **e**. Average choice probability for single neurons. Data bars correspond to the experimental results in Macaque MT in a similar task, from Wasmuht et al. (2019), Dodd et al. (2001), Britten et al. (1996). Photograph reproduced with permission from Terri Babers.

We next studied electrophysiological measures in our artificial network that reflect the relation of a given unit activity to the activity of neighboring units and to perceptual reports. First, our framework postulates that through stimulus-induced coupling, stimulus properties can modulate the coupling between units during perceptual inference. Consequently, stimuli that induce strong coupling such as the rotating cylinder should increase the effective local connectivity, measured as noise correlations between the activity of neighboring units. Furthermore, in the bistable regime, the activity of individual units strongly aligns with the global perceptual interpretation, since the recurrent interactions amplify shared interpretations across the population (Haefner et al., 2013). This alignment is typically quantified as choice probability, which measures how accurately a unit activity predicts the observer’s choice. Thus we expect higher choice probabilities for bistable stimuli.

We compared these metrics in the RNN between presenting either the random dot kinematogram or the rotating cylinder. As predicted, the rotating cylinder produced higher noise correlations and choice probabilities (Fig. 6d, e). The model also predicted that strong sensory evidence lowers noise correlations, because external drive reduces the relative influence of lateral interactions (Fig. 6d, SFM(*B >* 0)).

These predictions are consistent with empirical observations in area MT (the primary visual area encoding motion and depth) (Britten et al., 1996; Dodd et al., 2001; Wasmuht et al., 2019; Krug, 2020) in macaques viewing bistable structure-from-motion (SFM) stimuli or monostable random-dot motion (RDM) stimuli (Fig. 6d-e). Together, these findings support the idea that sensory input modulates lateral interactions within sensory areas, helping to shape the relation between the activity of single neurons to both local and population-level representations.

### 2.7 Classical bistable stimuli are characterized by strong stimulus-induced coupling

We have shown that stimulus-induced coupling explains bistable perception in the Necker cube (Fig. 2) and rotating Structure-From-Motion stimuli (Fig. 3). In this final section, we argue that stimulus-induced coupling is a defining property of bistable stimuli, across modalities. More specifically, bistable stimuli are composed of features that induce strong coupling, either via explaining away or (mis)alignment, driving the inference dynamics into a bistable regime. This contrasts with ambiguous but non-bistable stimuli such as the random dot motion stimuli (Figure 6), where the different stimulus features jointly contributing to the percept provide independent (i.e. non-coupled) sources of evidence.

For instance, in figure-ground stimuli such as the Rubin’s vase (Rubin, 1915), regions of the same color are likely to belong to the same surface and therefore are more likely to share depth (color-depth alignment, Fig. 7a-b). A large proportion of V2 neurons encode for border ownership locally, i.e. activate selectively when one side is in front (Zhou et al., 2000). Local communication between border-ownership V2 neurons encoding for different parts of the visual field in the form of positive coupling between neighboring representations is thought to help converge to a coherent global separation of figure and ground (Zhaoping, 2005). Our framework reproduces this, where bistability emerges through circular inference in stimuli such as the Rubin’s vase where no cue helps disambiguate the two interpretations (Fig. 7c).

**Figure 7.**
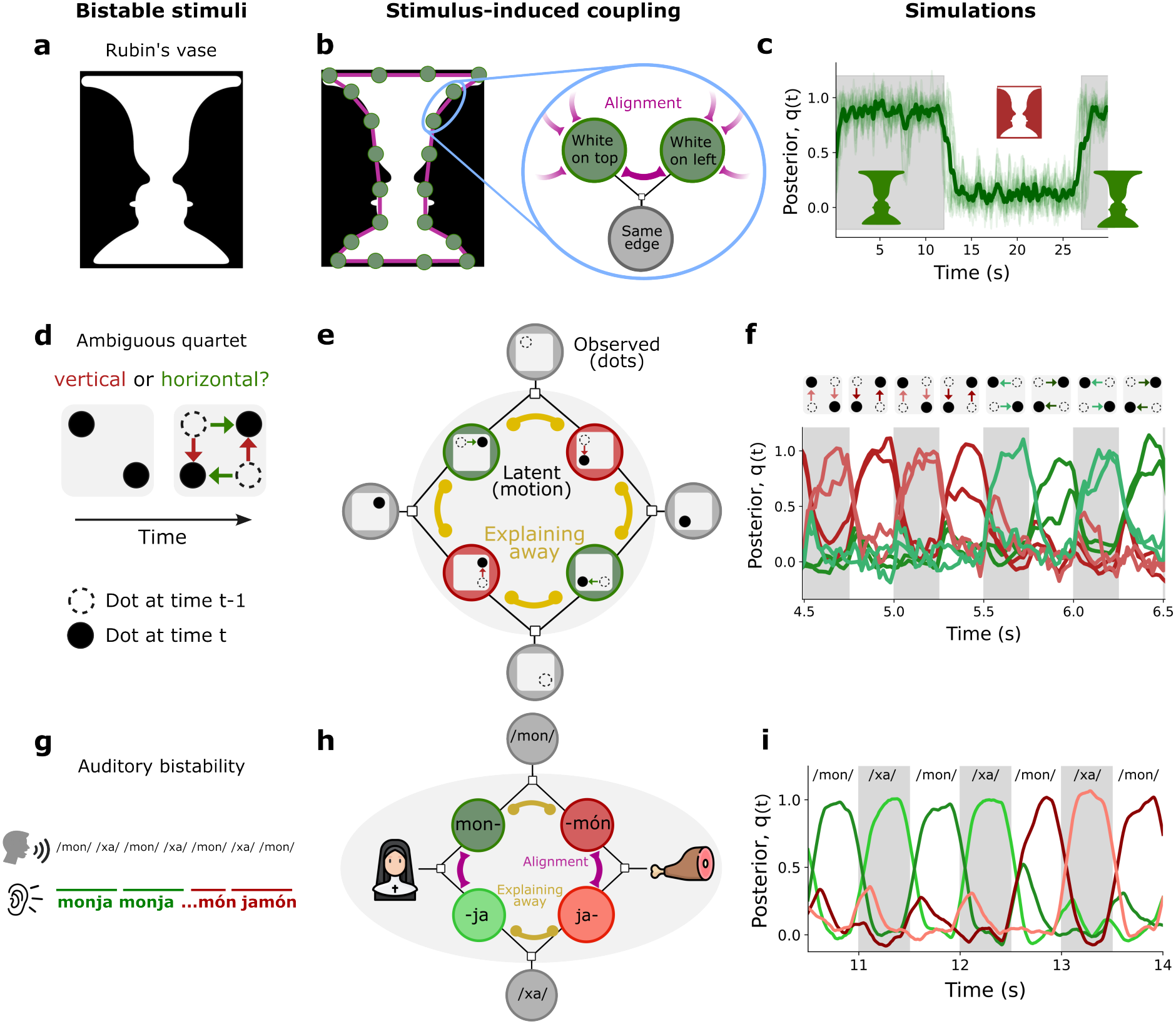
Strong stimulus-induced coupling explains common bistable stimuli. Left column: known bistable stimuli. Middle column: PGM representing the stimulus-induced coupling. Gray circles correspond to observations (i.e. stimulus features), while colored circles correspond to latent variables. Right column: simulations of the posterior over time *q*_*i*_(*t*), with associated alternations of percept. **a-c**. The Rubin’s vase, an example of figure-ground bistability. The presence of an edge between two variables induces positive coupling between latent representations coding for whether the white or black area constitute the background: patches of the same color likely correspond to the same object, thus the same depth ordering. The PGM is thus organized as a ring. Posterior *q*_*i*_ for all latent variables *x*_*i*_ (thin curves) and for the global percept (i.e. average posterior, thick curve), following clear bistable dynamics. **d-f**. The motion quartet, an example of bistable motion perception. Dotted circles correspond to the position of dots on the previous image. The PGM show 4 of the latent variables corresponding to dark curves in panel *f*. **g-i**. Example of bistability in speech perception through ambiguous syllabic grouping. The cartoons in **h** represent the two candidate words, *monja* (nun, left) and *jamón* (ham, right). The PGM shows the 6 latent variables, one for every syllabic interpretation and for every lexical entry, corresponding to the curves in panel *i*.

Bistability can also be present in motion perception, as in the motion quartet, a stimulus composed of a sequence of two images of two dots each. The ambiguity resides in whether dots move horizontally or vertically (Fig. 7d). Here, latent variables represent the motion of a single dot. Competition between interpretations emerges through local explaining away: the lower-left dot may correspond to the upper-left dot (vertical motion), or the lower-right dot (horizontal motion; Fig. 7e) in the previous image. This results in a chain of negatively coupled latents, where ‘the enemy of my enemy is my friend’: explaining away induces a strong negative coupling between the possible interpretations, and consequently bistability in the inference process (Fig. 7f). Altering the vertical or horizontal distances between dots modulates the dominance of the two percepts, as observed experimentally (Hock et al., 1993, 1997) (Supp Fig. S12). Finally, we extend the framework to auditory bistability. Here we use two Spanish words: *jamón* ([xamon], i.e. ‘ham’) and *monja* ([monxa], i.e. ‘nun’), which share the same phonetics but with the syllables swapped (Fig. 7g; Schwartz et al., 2012). When uttered repetitively, one can perceive either sequences of *ja-mon* or sequences of *mon-ja*, creating bistability (an English analog would be *seesaw-saucy*). For each syllable two interpretations compete through explaining away, where this syllable is either the first or second in the word (Fig. 7h). On top of this, positive coupling between syllabic constituents of a word (e.g. mon- and -ja) ensure that perceived sequences correspond to lexical entries. Those different sources of coupling combine to produce bistability between two consistent sequences of perceived words (Fig. 7i).

In summary, our framework naturally captures how bistability emerges through strong-induced coupling in classical bistable stimuli, across perceptual domains.

## 3 Discussion

### 3.1 A canonical computation revealed by bistable perception

Lateral interactions are pervasive in the sensory cortex, yet their computational role in perception remains poorly understood. Here we propose that they implement stimulus-dependent statistical coupling between features at the same hierarchical level, allowing perceptual inference to exploit the statistical structure of the environment (Fig. 1). Within this framework, bistable perception emerges when stimulus-induced coupling becomes too strong, causing lateral interactions to generate reverberatory activity.

We formalized this proposal within a normative framework of approximate probabilistic inference (Figs. 1, 2) and tested it using a new structure-from-motion paradigm in which sensory evidence and stimulus-induced coupling can be manipulated independently (Fig. 3). Increasing coupling produced three signatures of perceptual bistability: increased hysteresis (Fig. 4), longer dominance durations (Fig. 4), and bimodal confidence distributions (Fig. 5). Stronger coupling also altered various physiological markers of perceptual dynamics, such as pupil size and blink rate (Fig. 4). The probabilistic inference algorithm with triple-wise interaction can be emulated in a vanilla recurrent neural network. This network displays neural properties similar to those observed in macaque area MT, where bistable stimuli cause elevated noise correlations and choice probabilities (Fig. 6). Finally, the same principles apply to various perceptual domains and modalities, from apparent motion to figure-ground segregation and speech perception (Fig. 7). We therefore propose that stimulus-dependent coupling constitutes an algorithmic motif repeated throughout sensory systems, providing a parsimonious explanation of the behavioral and neural responses elicited by ambiguous and bistable stimuli (Fig. 1).

### 3.2 Lateral interactions in sensory cortices as a dynamical substrate for contextual integration

We propose that lateral interactions perform a canonical computation, repeated throughout sensory hierarchies: sensory information modulates the interaction between pairs of latent representations through latent-stimulus-latent (triple-wise) interactions. Depending on the stimulus, these interactions can induce positive coupling (alignment) or negative coupling (explaining away or misalignment), allowing local populations to perform context-sensitive probabilistic inference.

Two bodies of work support this view. First, the substrate: lateral connectivity is thought to be shaped by the statistical structure of the environment. Self-organizing and Hebbian models show that structured lateral connectivity emerges from correlated sensory experience (Sirosh and Miikkulainen, 1994), and normative and generative models derive lateral interactions from learned correlations in natural scenes, supporting context-sensitive inference and perceptual completion (Garrigues and Olshausen, 2008; Coen-Cagli et al., 2012; Zhang et al., 2016; Iyer et al., 2020). Recurrent networks trained on visual tasks develop lateral interactions to reproduce contour integration, contextual modulation, and object recognition dynamics; difficult to achieve in feedforward architectures (Kar et al., 2019; Kietzmann et al., 2019; Kubilius et al., 2019; Ernst et al., 2021). Consistent with these computational results, anatomical studies have found that lateral connections link neurons with similar feature preferences, such as orientation (Ts’o et al., 1986; McGuire et al., 1991; Ko et al., 2011; Cossell et al., 2015),or representing edges that fall along a common contour (Bosking et al., 1997; Chisum et al., 2003). This layout matches the co-occurrence statistics of edges in natural scenes, where nearby edges tend to be collinear, suggesting that the wiring reflects the regularities of the visual environment (Sigman et al., 2001; Geisler et al., 2001; Ben-Shahar and Zucker, 2004).

Second, the effective strength of these interactions is not static but dynamically reconfigured by the stimulus itself (Mastrogiuseppe and Ostojic, 2018; Nauhaus et al., 2009). Accordingly, the influence that a local stimulus exerts on its neighbors depends strongly on the surrounding visual context and its features (Kapadia et al., 1995; Stettler et al., 2002; Le Bec et al., 2022; Fu et al., 2026). Together, these results support our central claim: effective lateral interactions capture the statistical regularities of the environment, and are modulated by the stimuli, enabling normative inference.

### 3.3 Bistable perception emerging from strong feature coupling

Dynamical systems with multiple stable states constitute a natural framework for perceptual bistability, portraying the phenomenon in terms of an energy landscape with two or more attractor wells corresponding to the competing percepts (Moreno-Bote et al., 2007). Competition models combine mutual inhibition and recurrent excitation to produce perceptual alternations, successfully reproducing key empirical properties such as the distribution of dominance durations and their dependence on stimulus strength (Wilson, 2003; Brascamp et al., 2006; Moreno-Bote et al., 2007), summarized in Levelt’s laws (Levelt, 1965; Brascamp et al., 2015). More recently, normative and Bayesian models have interpreted bistable perception as a consequence of probabilistic inference under ambiguity (Hohwy et al., 2008; Weilnhammer et al., 2017).

Despite their explanatory power, these models generally assume the existence of competing perceptual interpretations and focus on the alternation dynamics once bistability is present, without addressing why some ambiguous stimuli elicit bistable perception whereas others do not (Brascamp et al., 2015). In our theoretical framework the sensory input itself determines whether bistability emerges or not. By incorporating statistical coupling between stimulus features, we observe a bifurcation between monostable and bistable regimes. This reframes bistable perception not as a generic consequence of competition, but as a stimulus-induced property arising from inference over strongly coupled features. Our work integrates the related hypothesis of feature binding as the source of perceptual bistability Schwartz et al. (2012) into a Bayesian computational framework. Weak coupling gives rise to a single-well landscape and stable inference, whereas strong coupling produces a double-well landscape with very stable, overconfident, alternating percepts. The competition observed in classical models is therefore not an assumption, but an emergent consequence of strong stimulus-induced coupling causing reverberation in recurrent circuits. Our framework thus unifies two modes of perception: classical ambiguous perception, where confidence scales with sensory evidence (Sanders et al., 2016); and bistable perception, where perception enters into pathological alternations between overconfident percepts.

### 3.4 Lateral versus feedback implementations

Our framework proposes lateral interactions encode statistical relationships between same-level features of the environment, contributing to contextual inference. During perception, lateral interaction could combine with feedback signals to converge to a coherent representation of the environment. For instance, in figure–ground perception, border-ownership signals in V2 (Zhou et al., 2000) rely both on horizontal propagation along contours (Zhaoping, 2005) and feedback signals (Lamme, 1995; Lamme and Roelfsema, 2000; Supèr et al., 2001; Craft et al., 2007). Previous work has framed bistable perception as the consequence of strong reverberation along bottom-up and top-down projections (Jardri and Denève, 2013; Leptourgos et al., 2020). This vertical form of circular inference may add to the horizontal circular inference we propose here. However vertical reverberations alone are unlikely to explain how stimulus features modulate bistable dynamics, e.g. following the shuffling procedure applied to the cylinder stimulus which primarily affects contextual information. Future work could disrupt higher areas such as superior parietal cortex (Kanai et al., 2011), or early visual cortex (Pascual-Leone and Walsh, 2001; Wokke et al., 2012), to causally assess the respective contributions of feedback and lateral interactions.

### 3.5 Lateral interactions in artificial intelligence

Our framework is also significant for artificial intelligence systems. The Boltzmann machine, a founding network architecture for performing complex probabilistic inference (Hinton and Sejnowski, 1983), does include lateral connections for inference. However, these connections were removed in Restricted Boltzmann Machines (Hinton, 2002), which was key to building efficient deep networks. Modern networks (e.g. convolutional, transformers, autoencoders) also lack lateral connections. Indeed removing lateral connections was actually motivated by the requirement of avoiding multistability during the inference process. Despite massive lateral connectivity in sensory areas, multistable perception remains largely an epiphenomenon of human everyday experience, emerging in response to synthetic stimuli rather than in ecological conditions. Our results suggest that, while humans are not immune to multistability as modern artificial networks are, this problem only arises for very non-ecological stimuli that overactivate lateral circuitry, leading to circular inference.

### 3.6 Conclusion

We propose that bistable perception emerges when stimulus-induced coupling between sensory features becomes overly strong, causing recurrent inference dynamics to enter a bistable regime. Our approach combining modelling, behavioral experiments and network simulations confirmed that increasing this coupling produces hysteresis, longer dominance durations, bimodal confidence distributions, and more shared neural variability. We propose that these effects arise from a canonical algorithmic motif repeated throughout sensory systems: observations modulate the coupling between pairs of latent representations through stimulus–latent–latent (triple-wise) interactions, allowing lateral circuits to implement contextual probabilistic inference over the statistical structure of the world.

## 4 Methods

### 4.1 Explaining away

Given our example (Fig. 1a, b), that my headphones (*H*) or my colleague’s mic (*M*) are not working are two events (*H* and *M*) with a priori low and independent (i.e. uncoupled) probabilities, say *p*(*H*) = *p*(*M*) = 0.05. These probabilities change after observing that I cannot hear them (event *S*): the likelihood of not hearing her is almost 1 if either of these events are true *p*(*S*|*H, M*) = *p*(*S*|¬*H, M*) = *p*(*S*|*H*, ¬*M*) = 0.95, while it is low if both are false, say *p*(*S*|¬*H*, ¬*M*) = 0.1. Now the posteriors *p*(*H*|*S*) and *p*(*M* |*S*) are no longer independent: observation *S* created a negative factorial coupling between *H* and *M* (see Supplementary Material)

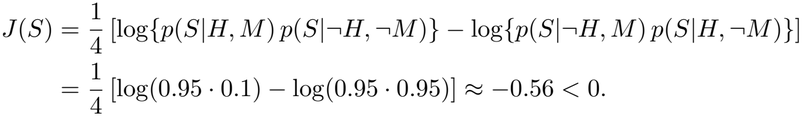

This is an example of what we call stimulus-induced coupling. Such coupling induced in latent factors with similar consequences is known as ‘marrying the parents’.

### 4.2 Alignment and misalignment

Consider two objects *A, B* belonging to the same class with prior probability 1*/*2 (Fig. 1c). For any feature *m* (color *C*, flavor *F*), let *v*_*m*_ denote the probability that same-class objects share feature *m*’s value; by symmetry, different-class objects share it with probability 1 − *v*_*m*_. Features are conditionally independent given class membership. Given a color match (*C*_*A*_ = *C*_*B*_), Bayes’ rule gives the posterior probability of shared class:

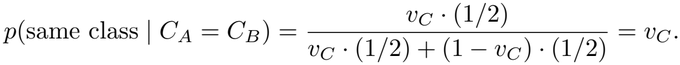

Averaging over the two possible class relationships, weighted by their posterior probabilities given the color observation, yields the probability of flavor agreement:

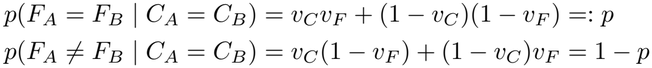

Modeling *p*(*F*_*A*_, *F*_*B*_) ∝ exp(*JF*_*A*_*F*_*B*_) gives

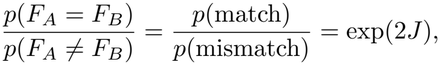

so when observing same color, *C*_*A*_ = *C*_*B*_,

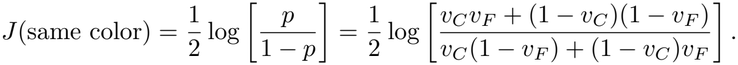

The same argument for an observed color mismatch gives *J* (different color) = − *J* (same color): alignment and misalignment correspond to the same coupling, with sign determined by the comparison of the two colors. Writing each feature’s logit *D*_*m*_ = log[*v*_*m*_*/*(1 − *v*_*m*_)] and using tanh(*D*_*m*_*/*2) = 2*v*_*m*_ − 1 together with cosh(2*y*) = (1 + tanh^2^ *y*)*/*(1 − tanh^2^ *y*), this reduces to (with *v* = *v*_*C*_ = *v*_*F*_):

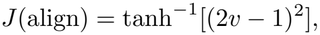

which is 0 for *v* = 1*/*2, and asymptotically increases as *v* departs from 1*/*2.

### 4.3 PGM for the Necker cube and rotating cylinder

#### Markov Random Field

We describe the internal probabilistic model of the world using a Markov Random Field (MRF): a joint distribution written as an energy function over variables **y**, *p*(**y**) ∝ exp(−*E*(**y**)), where lower energy means higher probability. The energy can include pairwise terms, coupling two variables at a time (∑_*i,j*_ *J*_*ij*_ *y*_*i*_*y*_*j*_), or triple-wise terms, coupling three at once (∑_*i,j,k*_ *J*_*ijk*_ *y*_*i*_*y*_*j*_*y*_*k*_). Some variables in **y** are *latent* (hidden properties to be inferred, e.g. depth) and others are *observed* (directly available sensory data, *s*).

#### General framework

The probabilistic graphical model for any stimulus considered here is built from *M* nodes with *N* neighbors each (an *M* × *M* adjacency / connectivity matrix). Each node is a binary latent *y*_*i*_ = ±1, encoding a property of the world to be inferred (e.g. the perceived depth of an edge or dot at a given location). As in the general energy above, every pair of latents carries both a pairwise term with strength *ν*_*ij*_ that exists regardless of the stimulus, *ν*_*ij*_ *y*_*i*_*y*_*j*_, and a triple-wise term linking the pair to whichever stimulus feature *s*_*ij*_ induces their coupling, *y*_*i*_*y*_*j*_ *f* (*s*_*ij*_); likewise every latent carries a baseline bias *a*_*i*_ *y*_*i*_ and a stimulus-dependent one *g*(*s*_*i*_) *y*_*i*_:

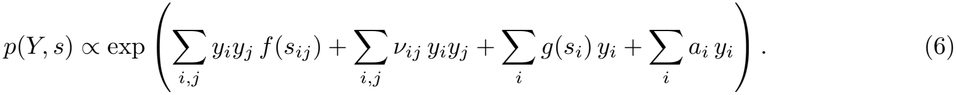

where the first two sums are over pairs of connected nodes (*i, j*). We compute the posterior by fixing the stimulus at its realized value, i.e. *p*(*Y* |*s*) = *p*(*Y, s*)*/p*(*s*). This turns each triple-wise term into an effective additional pairwise coupling; grouped with the pre-existing *ν*_*ij*_, every pair of latents ends up governed by a single stimulus-dependent coefficient:

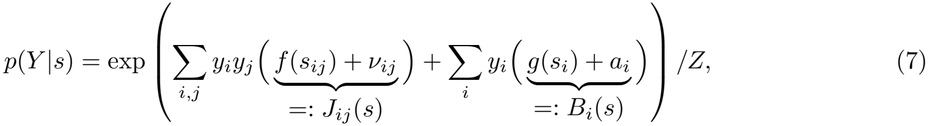

with *Z* the normalization constant. For every stimulus considered here, this coefficient takes the same magnitude across all connected pairs and all nodes, differing only by a fixed sign pattern *θ*_*ij*_(*s*) = ±1 that depends on which pair is being described, so *J*_*ij*_(*s*) = *θ*_*ij*_(*s*) *J* (*s*) and *B*_*i*_(*s*) = *B*(*s*):

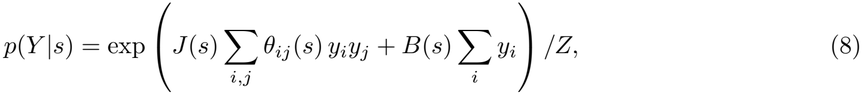

with *Y* = (*y*_1_, …, *y*_*M*_). We first analyze this system through the two scalar parameters *J* = *J* (*s*) and *B* = *B*(*s*) alone. Given the symmetry of the PGMs for the Necker cube and rotating cylinder, where a layer of positively-connected nodes is always connected negatively to a symmetric layer, we can flip the sign of half the variables, *X* = (*y*_1_, …, *y*_*M/*2_, −*y*_*M/*2+1_, …, −*y*_*M*_) (and same with *B*_*i*_), so that every connected pair becomes positively coupled under the new labeling (*θ*_*ij*_ = 1 throughout) — everything becomes positive and easier to work with.

#### Necker cube (Fig. 2)

*M* = 8 nodes (cube vertices), *N* = 3 neighbors each. Vertices connected by a horizontal or vertical edge are assigned *θ*_*ij*_(*s*) = 1 *>* 0 (alignment: such edges typically join points at the same depth in natural scenes); vertices connected diagonally are assigned *θ*_*ij*_(*s*) = −1 *<* 0 (misalignment). Here *J* and *B* are set directly (Fig. 2d) rather than through an explicit stimulus manipulation, to illustrate the mono/bistable regimes.

#### Rotating cylinder (Figs. 3–5)

*M* = 100 dots, *N* = 4 neighbors each (*N*-regular graph). Dots of the same color moving with similar velocity are assigned *θ*_*ij*_(*s*) = 1 (alignment: likely the same depth); dots of different colors moving in opposite directions are assigned *θ*_*ij*_(*s*) = −1 (misalignment: likely different depths). Coupling and bias are driven by the two stimulus manipulations, shuffling proportion and relative dot size, through the linear mappings *J* (*s*) = *J*_1_(1 − *p*(shuffle)) + *J*_0_ and *B*(*s*) = *B*_1_ *c*(*s*) + *B*_0_, with *c*(*s*) the depth cue.

### 4.4 Mean field inference

Mean Field inference (Friston et al., 2006) approximates the posterior *q*(*x*_*i*_) ≈ *p*(*x*_*i*_|*s*) assuming that all marginal posteriors are independent (i.e. full factorization):

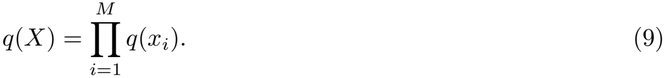

The approximate posterior is found by minimizing the Kullback-Leibler divergence between the true and factorized posterior distributions, using an iterative procedure (Bishop, 2006)

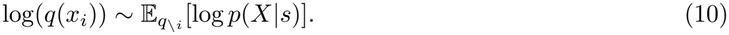

After plugging in the equation from the joint posterior distribution (1), we get the iterative map where the posterior for each variable *x*_*i*_ is updated based on the posteriors of its neighbors

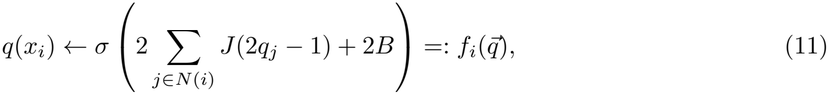

with *σ*(*z*) = (1+exp(−*z*))^*−*1^. We transform this sequence of discrete steps into a continuous-time dynamical system with similar dynamical properties (as in Zheng et al., 2020). We also included uncorrelated gaussian noise for each variable, mimicking stochasticity of sensory circuits:

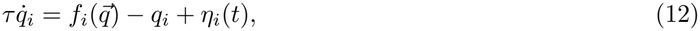

where *τ* is the time constant of the system, *η*_*i*_(*t*) ~ *N* (0, *σ*^2^), ⟨*η*_*i*_(*t*), *η*_*i*_(*t*′)⟩ = *σ*^2^*δ*(*t* − *t*′), and *q*_*i*_(*t*) ≈ *q*(*x*_*i*_ = 1). Note that the continuous-time (without noise) and discrete-update equations have identical fixed points, with identical stability properties.

#### Projection to 1D and dynamical analysis

The *M*-dimensional system above has a symmetric fixed point (given the symmetry of the graph) where every node takes the same value, *q*_*i*_ = *q*\* for all *i* (e.g. *q*\* = 0.5 when *B* = 0). We show (Supplementary Fig. S1; Supplementary Material) that as coupling *J* increases past a critical value *J*\*, this fixed point loses stability along the dominant eigenvalue direction (the uniform vector (1, …, 1)) while every other direction stays stable, since the gap to the next eigenvalue is always large enough for an *N*-regular graph. This means that near the transition, the effectively *M*-dimensional dynamics collapse onto a single scalar variable evolving along this one direction:

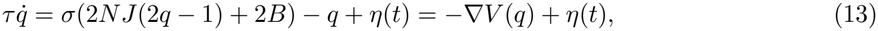

where *η*(*t*) ~ *N* (0, *σ*^2^). This is valid when *J <* 1*/λ*_2_, the second graph eigenvalue. For graphs whose nodes have the same number of neighbors (i.e. N-regular graphs), the maximum eigenvalue is *λ*_*max*_ = *N*. For the Necker cube graph, the eigenvalues are (3, 1, 1, 1, −1, −1, −1, −3). Therefore, this dimensionality reduction is valid for *J <* 1*/λ*_2_ = 1. Further, it applies to the 8-dimensional system of the Necker cube (*N* = 3) and to the 100-dimensional system of the cylinder (*N* = 4).

For *B* = 0, the critical coupling *J*\* = 1*/N* yields a pitchfork bifurcation. For |*B*| *>* 0, the critical coupling *J*\* at the bifurcation satisfies *f* (*q*\*) − *q*\* = 0 (fixed point condition) and *f* ′(*q*\*) − 1 = 0. Which gives

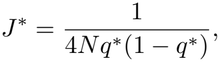

where *q*\* is the value of *q* at which the bifurcation takes place. The corresponding critical bias *B*\* is given by

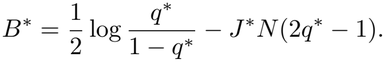

The equations are solved parametrically: *q*\* is varied across the unit interval, yielding the bifurcation curve (*J*\*, *B*\*) that separates the monostable and bistable regimes, and forming a saddle-node bifurcation.

#### Potential

The potential *V* (*q*) is computed by integration of the deterministic part of the 1D equation,

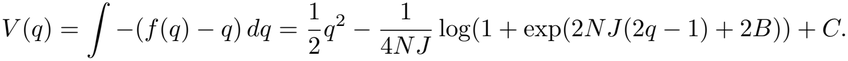

#### Unstable fixed points

Unstable fixed points can be computed with the inverse map

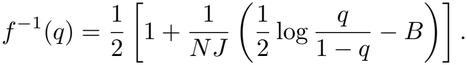

#### Boltzmann distribution

For the 1D Langevin equation the stationary distribution satisfies the Boltzmann equation *p*(*q*) ∝ exp (−2*V* (*q*)*/σ*^2^).

### 4.5 Experimental paradigm

Participants viewed stimuli on a screen with 60 Hz frame rate at a viewing distance between 60–80cm, controlled with a fixed chin rest. The experiment was coded using the Psychophysics Toolbox on Matlab (Brainard, 1997). We recorded eye-tracking data with Tobii Pro Fusion with 60 Hz sampling rate. Each stimulus was composed of 300 green and 300 red dots within a rectangle of size (2*R*_*cyl*_, 10) degrees, where *R*_*cyl*_ is the radius of the fictitious cylinder of radius *R*_*cyl*_ = 4 degrees. The colors were iso-luminant with the background. All dots moved horizontally, in one direction for one color and the other direction for the other color (the association between color and direction was counterbalanced across trials). In the no-shuffle condition, the instantaneous speed *V* (*t*) of each dot was set by the velocity field at its *x*-coordinate as

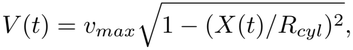

where *v*_*max*_ = 2*R*_*cyl*_*/T*_*cyl*_ is the maximum speed (for dots at the vertical midline of the stimulus), and *X*(*t*) the instantaneous position in the *x*-coordinate. *T*_*cyl*_ is the rotation period of the cylinder (5 seconds). To prevent dots from accumulating near the edges, dots were removed when |*X*| *>* 0.9 *R*_*cyl*_. In addition, a fixed proportion of dots were eliminated at each frame (*f* = 0.001). Removed dots were replaced by dots of the same color appearing at a random horizontal coordinate of the screen. In the shuffle condition, the velocity of the given proportion of dots (70% or 100%) was shuffled within each colored set.

The baseline dot size *D*_*s*_ was drawn independently for each dot from a uniform distribution between 2 and 6 pixels. The depth cue *c* was provided by changing the relative size of dots of different colors: the size of all dots was scaled using *D* = *D*_*s*_ · (*f*_*d*_)^*c*^ for dots cued to be “in front” and *D* = *D*_*s*_ · (*f*_*d*_)^*−c*^ for dots cued to be “in the back”, with *f*_*d*_ = 1.3.

In all tasks, participants reported which color they perceived to be in front, and received no feedback. A bistable cylinder stimulus rotating over the horizontal axis was presented for 300 ms before each sequence to reduce after-effects from preceding stimuli. Participants were instructed to ignore these stimuli. Then participants had to maintain fixation for 400ms at the fixation point in the center of the screen to initiate the stimulus. All volunteers gave their informed consent. The study was approved by the Ethics Committee of the UAB (reference CEEAH CA26).

#### Experiment 1 (long stimulus)

We tested *n* = 39 volunteer participants (22 females and 17 males, age 18-54). They were asked to continuously report with the left/right keys which color they perceived as moving in front. They first performed 8 training trials to get familiarized with the task. They then performed a total of 108 trials of 26 seconds each, equally divided between trials with one-cycle periodic stimulus, trials with two-cycle periodic stimulus and stochastic evidence trials. Presentation order was pseudo-random, with no more than two consecutive trials of the same condition. The 36 trials in each condition were further subdivided in 12 trials for each level of shuffling proportion. In periodic stimulus trials, the depth cue varied linearly from *c* = −3 to *c* = 3 and back to *c* = −3, or the reverse, with the initial sign selected randomly. This cycle was presented once (one-cycle trials) or twice (two-cycle trials) within the 26 s. For the stochastic evidence trials, we sampled the depth cue from a normal distribution with zero mean and standard deviation of 0.75 (i.e. 95% probability to be between (−1.5, 1.5)) in frames separated by 250 ms. The value of the depth cue at each frame was linearly interpolated between contiguous samples.

The session lasted on average 55 minutes. Subjects received monetary compensation that depended on their engagement (12€ + 5€ × *p*(pressing), where *p*(pressing) is the proportion of time they were pressing a key) and were informed previously of the bonus evaluation criterion.

#### Experiment 2 (short stimulus presentation)

We tested *n* = 32 volunteer participants. The stimulus presentation lasted *T* = 1s. Then, participants were asked to report the color they perceived in front together with the associated confidence (or perceptual clarity). They did so by moving the mouse in a continuous horizontal bar, where the center corresponding to maximal uncertainty, the right side was associated to perceiving dots moving to the right on front, and similarly for the left side. There was no time limit for responding. In each trial the proportion of shuffle dots *p*(shuffle) was drawn randomly from 3 levels (0%, 70% or 100%), the fixed depth cue *c* was drawn from 7 possible values [−1, −0.8, −0.4, 0, 0.4, 0.8, 1]. Each combination of shuffling proportion and cue strength was repeated on average 44 times, for a total of 528 trials per subject. The session lasted on average 50 minutes. Subjects received no feedback. Subjects received monetary compensation that depended on their performance (10€ + 5€ × *p*(correct), where *p*(correct) is the proportion of responses where the participant responded aligned with the depth cue *c*, ignoring when *c* = 0).

### 4.6 Eye-tracking pre-processing

Eye-tracking data (gaze and pupil size) was pre-processed based on procedures in Brascamp et al. (2021). Gaze position and pupil sizes were first averaged across eyes. We defined fixation breaks when the gaze was outside of a circle of radius 0.1 (normalized units, n.u.) from the center.

For blinks, we linearly interpolated the pupil size during the interval from 50 ms before the blink to 50 ms after the blink. We saw a tendency of the pupil size to drift downward along each trial (Knapen et al., 2016), and we followed Van Slooten et al. (2017) and Brascamp et al. (2021), and fitted and then subtracted an exponential curve to each trial’s pupil size data. Each trial’s residual was then low-pass filtered using a third order Butterworth filter with a cut-off frequency of 6 Hz, and z-scored. Blink time corresponded to the onset of periods with missing values. We observed a strong modulation of the pupil size with the average dot size (which increased with absolute depth cue |*c*(*t*)|). To correct for this confound, we regressed out this effect of the absolute depth cue at each timepoint |*c*(*t*)| (i.e. we performed linear regression with |*c*(*t*)| as regressor and used the regression residuals as pupil signal for subsequent analyses). Plots of pupil dynamics are downsampled to 20 Hz. For blink rate, we downsampled to 10 Hz. The maximum/minimum values around a switch were defined in a window of 4s centered at the time of switch. That is because subjects showed some variability in the latency of peaks. The qualitative results hold independently of the windows size.

### 4.7 Behavioral analysis

#### Experiment 1 (Long stimulus)

We discarded 4 subjects who gave fewer than 2 different choices (e.g. L, R) on average across each cycle of oscillatory trials (median was 3 different responses). Response curves were obtained in periodic stimulus trials by averaging the response across trials in each condition for each timepoint for both the ascending and the descending phase. We computed the hysteresis as the area between the curves for each subject, using the Riemann sum. Dominance duration was computed as the time between two switch events. The psychophysical kernel for each subject was obtained by aligning depth cue signals *c*(*t*) to each switch event in the stochastic evidence condition, and then averaging across switch events. Sometimes, two simultaneous keypresses were registered as participants released one key and pressed the other. We relabeled these events as single keypress corresponding to the newly pressed key (these overlaps never lasted more than 300 ms). Similarly, when no keypress was registered for less than 300 ms, this interval was relabeled to the identity of the next pressed button.

#### Experiment 2 (Short stimulus)

Confidence reports were measured on a scale from 0 to 1 to facilitate comparison with model posterior, where 0 and 1 correspond to the leftmost and rightmost responses, respectively (“100% that leftward/rightward-moving dots were on front”). We defined the absolute confidence as *q*_*a*_ = |2*q*_*data*_ − 1| ∈ [0, 1] so that close to 0 and 1 values of *q*_*data*_ correspond to the same level of confidence *q*_*a*_. Depth cue congruent with choice was defined by multiplying the trial depth cue *c* with the participant binary choice (−1, 1). Positive values signal congruence (and “correct trials”), negative values signal incongruence (and “incorrect trials”).

Linear mixed models: we regressed absolute confidence with (1 − *p*(Shuffle)), stimulus congruence with each trial’s choice, and their interaction; fit with random slopes per subject.

Sarle’s bimodal coefficient (Pfister et al., 2013) for a finite sample is defined as

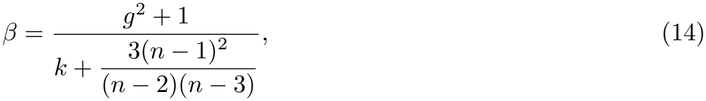

where *n* is the number of items in the sample, *g* is the sample skewness and *k* is the sample excess kurtosis.

### 4.8 Fitting

For Experiment 1, we fitted the pattern of switches in the periodic stimuli trials to the perceptual inference model. In the model, the perceptual variable fluctuates according to Eq. (3). Switches from left to right percepts (resp. from right to left) occur when the perceptual variable hits the value 0.5 + *γ* (resp. 0.5 − *γ*). The dynamics is thus described by the Fokker-Planck equation with state-dependent leak, time-dependent drift (as the stimulus evidence was dynamically modulated) and single collapsing bound. We used the pyddm package to perform maximum-likelihood estimation as it natively handles this type of fitting problem (Shinn et al., 2020). The model contained 7 parameters: *J* _0_ and *J* _1_ for the linear mapping from *p*(shuffle) to coupling strength *J*; *B*_0_ and *B*_1_ for the linear mapping *c* to *B*, the noise variance *σ*^2^, the confirmation bias parameter (*γ*), and non-decision time *NDT* (i.e. constant time offset between perceptual switches and button presses, capturing fixed motor delays). We fixed the bias term *B*_0_ to 0 as subject responses showed very weak lateral bias. Parameter recovery analysis showed that non-decision time could hardly be identified together with parameters *J*_0_ and *γ*, and so we estimated a fixed value from stochastic evidence trials. We took the median (across subjects) time of peak before a perceptual switch for each subject (Supplementary Fig. S5b), and used the median of this value across subjects (= 516.67ms) as *NDT*. This left 5 free parameters to be fitted from each participant data: *J*_1_, *J*_0_, *B*_1_, *σ* and *γ*. Parameter bounds were set to [−0.1, 0.4] for *J*_1_, [−0.1, 0.4] for *J*_0_, [0, 0.7] for *B*_1_, [0.05, 0.3] for *σ*, and [0, 0.4] for *γ*. We set time and decision variable resolution to *dt* = 0.005s and *dx* = 0.005 respectively. A further parameter recovery analysis using the same paradigm as our experimental data confirmed all 5 parameters were well identified (Supplementary Fig. S9a-b).

For Experiment 2, we assumed that the posterior *q*_*k*_ directly mapped on the confidence reports. Assuming that the posterior reaches stationarity, its distribution follows:

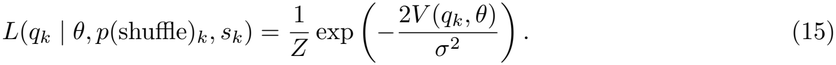

The model now included 5 parameters: (*J*_0_, *J*_1_) and (*B*_0_, *B*_1_)for linearly mapping *p*(shuffle) to *J* and *c* to *B*, respectively; and the noise variance *σ*^2^. We fitted the model for each individual subject through maximum likelihood estimation. To limit the impact of possible outliers on parameter estimation, we used a mixture of two distributions, the approximated distribution and a contaminant distribution (Huber, 1964)

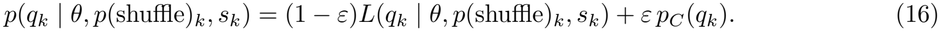

The contaminant was simply set as a uniform distribution (with confidence bounded between 0 and 1), i.e. *p*_*C*_(*q*_*k*_) = 1. The mixture parameter *ε* was set to 10^*−*3^. The optimization procedure relied on Bayesian adaptive direct search (BADS) (Acerbi and Ma, 2017), implemented in the PyBads package. Parameter bounds were defined as: [−0.5, 1] for *J*_1_, [−0.5, 1] for *J*_0_, [−0.2, 1.5] for *B*_1_, [−0.8, 0.8] for *B*_0_, and [0.05, 0.4] for *σ*. A parameter recovery test confirmed all 5 parameters were well identified (Supplementary Fig. S9c-d).

### 4.9 Simulations

#### Simulation of periodic evidence trials

These trials were simulated by integrating equation (3) using Euler method with dt = 5 ms, and the fitted parameters for each subject. A perceptual switch was registered when *q* crossed the bound 0.5 ± *γ* (where the sign depends on the current percept), and the reported switch was applied after a fixed non-decision time (NDT= 516.67ms, see Fitting section).

#### Simulation of stochastic evidence trials

These trials were simulated by integrating (3) using Euler method with dt = 1*/*60 s, and the fitted parameters of each subject. We added an adaptation variable *a* (Moreno-Bote et al., 2007), giving the coupled system

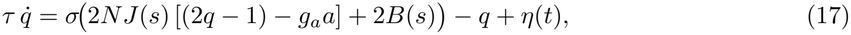

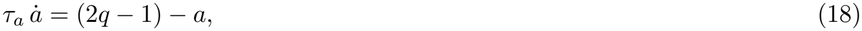

with adaptation gain *g*_*a*_ = 0.6 and slow time constant *τ*_*a*_ = 100 *τ*. The noise *η*(*t*) was drawn from an Ornstein–Uhlenbeck process with time constant *τ*_OU_ = 1*s* and standard deviation *σ* (fitted from each participant). A perceptual choice was registered as in the periodic evidence trials.

#### Simulations of short stimuli trials

These trials were simulated by integrating equation (3) using Euler method with dt = 10 ms, and the fitted parameters of each subject, with *τ* = 0.2 s.

### 4.10 Null model

For both experiments, we defined a null model where there was no modulation of the coupling by the *p*(shuffle), i.e. *J* = *J*_0_. We fitted the models as described above, setting *J*_1_ = 0. We then compared models with the Akaike Information Criterion (AIC). On average, the full model showed better performance (Supplementary Fig. S4 and S8). However, for Experiment 2, in some cases the effect of the coupling was undermined by the fact that some subjects tended to use extreme confidence reports in all conditions. That made some distributions look bimodal in all conditions, which could be captured by intercept parameter *J*_0_ alone, with no impact from the slope *J*_1_.

### 4.11 Perceptual change

We defined perceptual change as the instantaneous rate of change of the posterior. For each switch, we aligned the posterior *q*(*t*) and normalized it to the interval between the two decision bounds (0.5 ± *γ*), so that 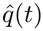 gives a measure of how far the system is from the bounds. We then computed the perceptual change *α* as a discrete lagged derivative, 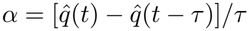, with a lag of *τ* = 0.25 s, and averaged the resulting traces across switches and participants. This quantity measures how quickly the percept moves between interpretations.

## 4.12 Embedding in recurrent neuronal network

The mean-field inference for a binary PGM with pairwise interactions can be embedded in the recurrent dynamics of a firing-rate recurrent neural network (RNN), where the firing rate of neurons *r* and their connectivity *W* encode the approximate posterior *q* and the interaction strength *J*, respectively Zheng et al. (2020). Below we extend this result to binary PGMs with triplewise interactions implementing stimulus-induced coupling. Two features are central. First, the network connectivity and parameters are *fixed*, only the external input varies across conditions. Changing this input changes the network’s *effective* connectivity, and hence its dynamical regime (mono- vs. bistable). Second, the dynamics are entirely *local* : every variable in the network updates its state only from the inputs it receives from its immediate neighbors.

The general formula for mean-field with stimulus-induced coupling is:

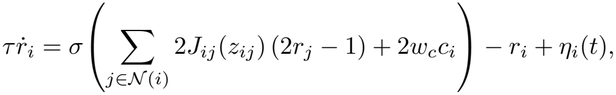

The stimulus *s* is decomposed into vectors **z** and **c**, where *z*_*ij*_ is the stimulus features that modulate coupling between latent variables *i* and *j* (i.e. the velocity dissimilarity between dots *i, j* in the rotating cylinder); *c*_*i*_ is the sensory evidence for variable *x*_*i*_ (i.e. depth cue of dot *i*); and *η*_*i*_(*t*) ~ *N*(0, *σ*^2^). We show below that this dynamics can be obtained without the stimulus *z*_*ij*_ modulating directly the coupling between latent units *i* and *j*. Instead, it acts through a set of auxiliary variables 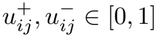 associated with each directed connection *j* → *i* (Supplementary Fig. S10). Each auxiliary unit reads *only* its presynaptic neighbor *r*_*j*_ and evolves as

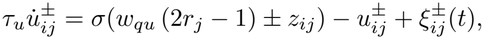

where *τ*_*u*_ = 0.2*s* ≪ *τ* = 25*s*, so the auxiliaries track their neighbor quasi-instantaneously. Each posterior unit likewise updates from only its local inputs: a fixed neighbor coupling plus the auxiliary drive from the same neighborhood,

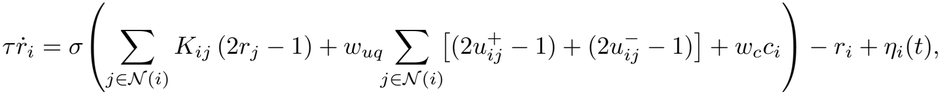

with *η*_*i*_(*t*), 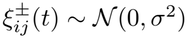. Because the auxiliaries are themselves driven by the stimulus, the *effective* coupling between two neurons 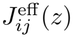 is not a free parameter but a function of the input (Mastrogiuseppe and Ostojic, 2018). Linearizing at the symmetric point *r* = 1*/*2, 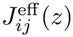 is the sum of the fixed term *K*_*ij*_ and a stimulus-dependent contribution routed through the auxiliaries (see Supplementary Material),

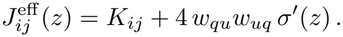

Thus the same frozen network, driven by different inputs, self-organizes into a strongly coupled (bistable) regime for stimuli that yield large *σ*′(*z*) and into a weakly coupled (monostable) regime otherwise. Since *σ*′(*z*) decreases as |*z*| grows, we used *z* = 0 to obtain strong effective coupling (bistable regime) and *z* = 6 to obtain weak effective coupling (monostable regime). We used *w*_*uq*_ = *w*_*qu*_ = *w*_*c*_ = 1.

An alternative method to implement mean-field over a triplewise PGM in an RNN is presented in Supplementary Material (Supplementary Fig. S11). There, triple-wise connections in a PGM are first converted to a purely pairwise PGM with auxiliary variables. Mean-field inference over that pairwise PGM is implemented using a RNN as explained in Zheng et al. (2020).

We simulated this system 500 times for *T* = 2 s (the trial duration of Wasmuht et al., 2019) using the Euler method with *dt* = 10 ms, and *σ* = 0.1. To capture the heterogeneity of biological networks, we added a symmetric random matrix *X* to the *N*-regular connectivity *θ*, giving

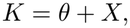

with *X*_*ij*_ ~ *N* (0, *α*^2^) and *α* = 0.25. neighbors (*i, j*) were defined by a cutoff on the connection strength, |*K*_*ij*_ | ≥ *α*, whose exact value did not affect the qualitative results.

Choice probabilities (CP) were computed classically as the area under the ROC curve obtained by comparing the distributions of neural activity associated with each binary choice. The choice on each simulation was taken as the sign of the overall mean activity during the last 250 ms, and single-neuron activity was averaged over the same 250 ms window preceding the choice. This measure corresponds to the probability that an ideal observer could correctly predict the system’s choice from the firing rate using an optimal threshold.

### 4.13 Modeling other stimuli

#### Rubin’s vase

We run a simulation of 20 units, with a ring-like structure where each unit encodes the posterior probability that the white area in its receptive field corresponds to background, emulating the border-ownership neurons from V2 (Zhou et al. (2000); Zhaoping (2005)). The connectivity was set as a sharp decaying exponential with decaying constant *λ* = 0.1. We then run equation (2) with positive coupling given by alignment *J* = 0.7, and *B* = 0.

#### Ambiguous quartet

For this stimulus we used a generative model with 8 latents, each representing the posterior for one possible apparent motion (4 horizontal and 4 vertical) as the cause of the stimulus. Each latent *y*_*i*_ encodes movement (*y*_*i*_ = 1) or no movement (*y*_*i*_ = −1) along its edge. The two orientations form two rings of four latents: within a ring we coupled the two motions that share an orientation (opposite edges); across rings each latent was coupled to its counterpart with reverse motion, so that a horizontal motion is more likely to be followed by another horizontal motion. All fixed couplings were positive with strength *K* = 0.6. We additionally placed a prior toward no movement (Shivkumar et al., 2025), *B*(*y*_*i*_ = −1) = 3. At each timestep *t*, the stimuli consisted of 4 observed variables that represent the 4 locations of the dot: 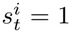 if the dot is at location *i* and 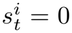 if it is not. The likelihood of a dot’s appearance factorizes over its incident edges: each moving edge contributes evidence that decreases with its length *ℓ*_*e*_ (set by the aspect ratio *d*: 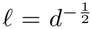 horizontally, 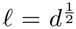 vertically), while a dot left unexplained by all its edges is assigned a floor *ε* ≪ 1,

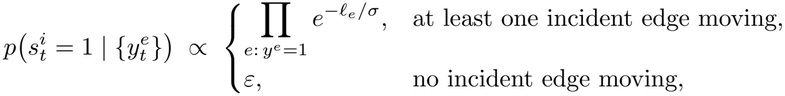

with *σ* the sensory noise. We then ran mean-field inference over the whole graph, updating each latent from its neighbors. Since a dot is shared by incident edges of both orientations, the observation induces an *effective* coupling between their motion latents *y*_*i*_, *y*_*j*_ (an explaining-away term), given by

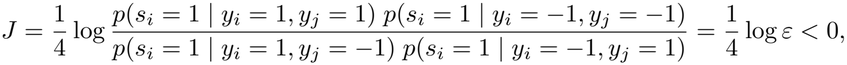

negative (competitive): two motions that could each explain the same dot suppress one another. Its magnitude is set by the unexplained-dot floor *ε*, while the aspect ratio enters the single-latent fields (∝ *e*^*−l/σ*^), biasing which orientation is perceived (Supp. Fig. S12).

#### Ambiguous speech segmentation

We modelled inference for the *monja*-vs-*jamón* stimulus using a ring-like structure with 4 units, where the connections are positive if the corresponding units represent syllables from the same word (e.g., ja- and -món), an alignment given by the lexical entries; and negative when they compete to explain the same observation (e.g., mon- and -món compete to explain hearing /mon/), produced by explaining away. We then run equation (2) with a dynamical stimulus representing hearing /mon/ or /ja/ that inputs the corresponding units, *J* = 2, and no additional bias: the stimulus itself only toggles which pair of units is currently linked by the explaining-away edge (mon-/-món during /mon/, ja-/-ja during /xa/), while the two alignment edges (mon-/-ja and ja-/-món) stay fixed throughout.

## Supporting information

Supplementary Material: mathematical derivations

Supplementary Video 4: fully shuffled velocities with depth cue

Supplementary Video 3: rotating cylinder with depth cue

Supplementary Video 2: fully shuffled velocities, no depth cue

Supplementary Video 1: rotating cylinder, no shuffling, no depth cue

## Acknowledgements

This work was supported by MCIN/AEI/10.13039/501100011033 and FSE+ (grants PID2019-111629GB-I00, PID2022-143311NB-I00, PRE2022-101492, RYC-2017-23231 and RYC2022-037595-I); by the Spanish State Research Agency, through the Severo Ochoa and María de Maeztu Program for Centers and Units of Excellence in R&D (CEX2020-001084-M). We thank CERCA Programme/Generalitat de Catalunya for institutional support.

## 5 Supplementary figures

### Levelt’s laws

**Supplementary Figure 1.**
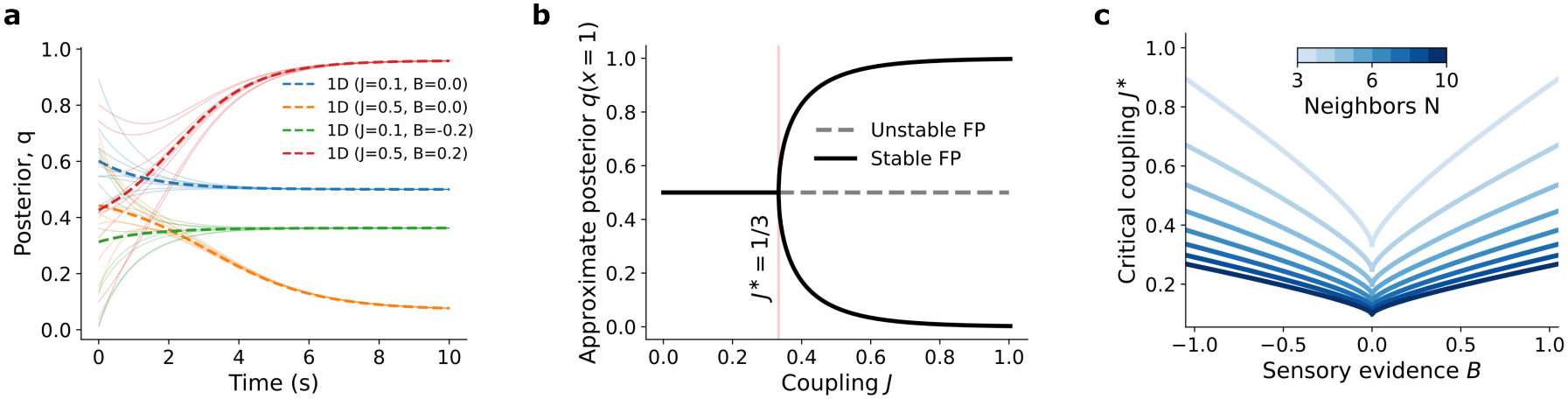
Dynamical analysis of the model. **a**. Different examples of dynamics for the Necker cube. 1D projection (*q*(*t*) = ∑*q*_*i*_(*t*)*/*8, dashed lines) and the original 8D traces (*q*(*t*), solid lines) over time. **b**. Pitchfork bifurcation at *J*\* = 1*/*3. Fixed points vs *J*, with *B* = 0. **c**. Critical coupling *J*\* vs *B*, depending on the number of neighbors (*N* = 3 for the Necker cube).

The model presented here shows promising evidence that bistability can emerge from strong stimulus-induced coupling (and thus from circular inference). However, to validate it as model of bistable perception, it must also reproduce established psychophysical regularities. The most fundamental of these are Levelt’s laws (Levelt, 1965): four propositions that relate stimulus strength to the phenomenology of binocular rivalry, later generalized to other bistable percepts (Klink et al., 2008). A system governed by a double-well potential with the properties of ours is well suited to satisfy these laws (Moreno-Bote et al., 2010). Although the laws have been refined in light of more recent findings (Brascamp et al., 2015), their core predictions remain stable and represent a powerful benchmark for new models. Below we summarize Levelt’s laws (Klink et al., 2008):

1. Increasing the stimulus strength of one perceptual interpretation of a bistable stimulus increases the predominance of this perceptual interpretation (i.e. its fraction of total viewing time).
2. Manipulations of stimulus strength of one perceptual interpretation of a bistable stimulus will mainly influence the average dominance duration of the perceptual interpretation corresponding to the stronger stimulus.
3. Increasing the stimulus strength of one perceptual interpretation of a bistable stimulus will decrease the average rivalry reversal rate (or alternation rate; updated formulation, see Brascamp et al., 2015).
4. Increasing the general stimulus strength of a bistable stimulus will increase the average rivalry reversal rate.

Moreover, Moreno-Bote et al. (2010) showed that the alternation rate, as a function of perceptual predominance, follows the shape of the entropy of a binary system *H*(*q*) = −*q* log_2_ *q* − (1 − *q*) log_2_ (1 − *q*) (Supplementary Fig. S2c): reversals are most frequent when the two interpretations are equidominant and become rarer as either one takes over. They further reported that the two dominance durations share a log–log relationship (Supplementary Fig. S2d); a slope close to −1 implies *T* (*x*=1) *T* (*x*=−1) ≈ const, i.e. the durations are reciprocal, as expected for noise-driven escape over a double well whose two barriers shift antisymmetrically with the sensory evidence. Supplementary Fig. S2 shows that our framework reproduces these findings together with Levelt’s four propositions.

**Supplementary Figure 2.**
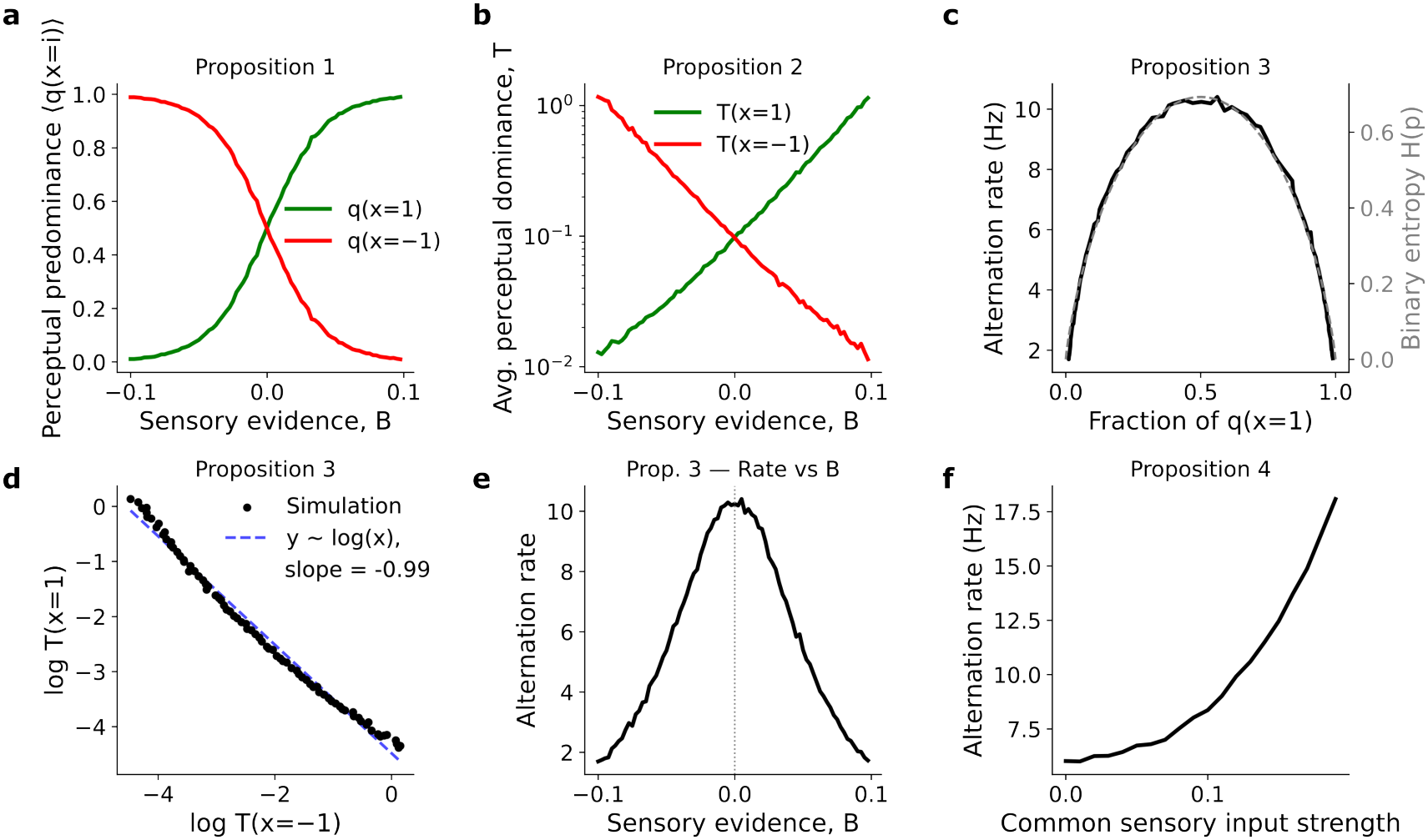
Levelt’s laws. Panels **a**–**e** use the one-dimensional mean-field reduction of the network (*N* = 3, *J* = 0.42, noise *σ* = 0.1), sweeping only the sensory evidence *B* and reading out the percept by thresholding the population activity at 0.5. **a**. Average predominance vs sensory evidence, for both interpretations. **b**. Average dominance duration *T* vs sensory evidence, for both interpretations of the Necker cube (corresponding to all *x*_*i*_ = 1 or all *x*_*i*_ = *−*1). **c**. Alternation rate vs predominance *q*. The dashed line represents binary entropy *H*(*q*) on a different scale. See the correspondence between the two. **d**. Log-log plot of the dominance durations for both interpretations. The dotted line indicates linear regression fit. **e**. Same as **c**, but vs sensory evidence. **f**. Alternation rate in Hz vs common sensory evidence for both interpretations, simulated with the full 8-dimensional network: the two interpretations are the two halves of the population, each half receive either +*b* or *−b* inputs, so that increasing the common sensory strength |*b*| support both interpretations — i.e. effectively frustrating the graph — while keeping predominance balanced.

**Supplementary Figure 3.**
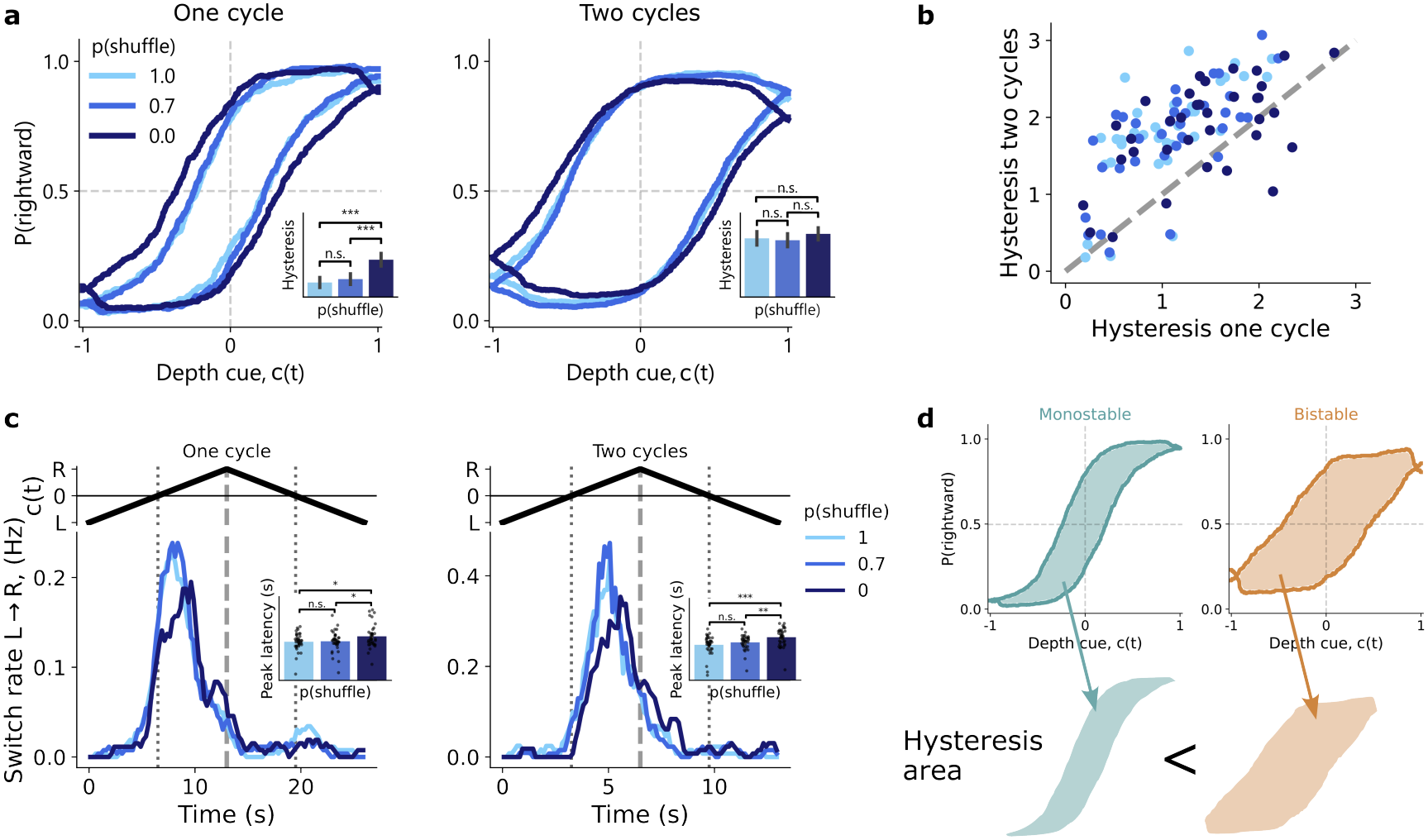
Hysteresis in data. **a**. Proportion of rightward responses vs depth cue *c*(*t*) conditioned on shuffling proportion in periodic stimuli trials, for one-cycle (left, same as Fig. 4c) and two-cycle sequences (right). Same structure as Fig. 4c. b. Hysteresis for one cycle vs hysteresis for two cycle trials (each dot represents a participant and a given shuffling proportion). The hysteresis was larger for two cycles than for one cycle for almost all participants. **c**. Rate of switches from leftward to rightward button presses as a function of time within sequence, for the different shuffling proportions, averaged across subjects. Left: one cycle per sequence; right: two cycles per sequences. Top: depth cue reference. **d**. Top: Same as **a** left, but separating trials based on the dynamical regime predicted by the fitted model. Left: trials corresponding to monostable regime. Right: bistable regime. Bottom: hysteresis area taken as the area between ascending and descending response curves. Throughout the figure, stars indicate significance of a paired t-test: ^***^: *p <* 0.001, ^**^: *p <* 0.01, ^*^: *p <* 0.05.

**Supplementary Figure 4.**
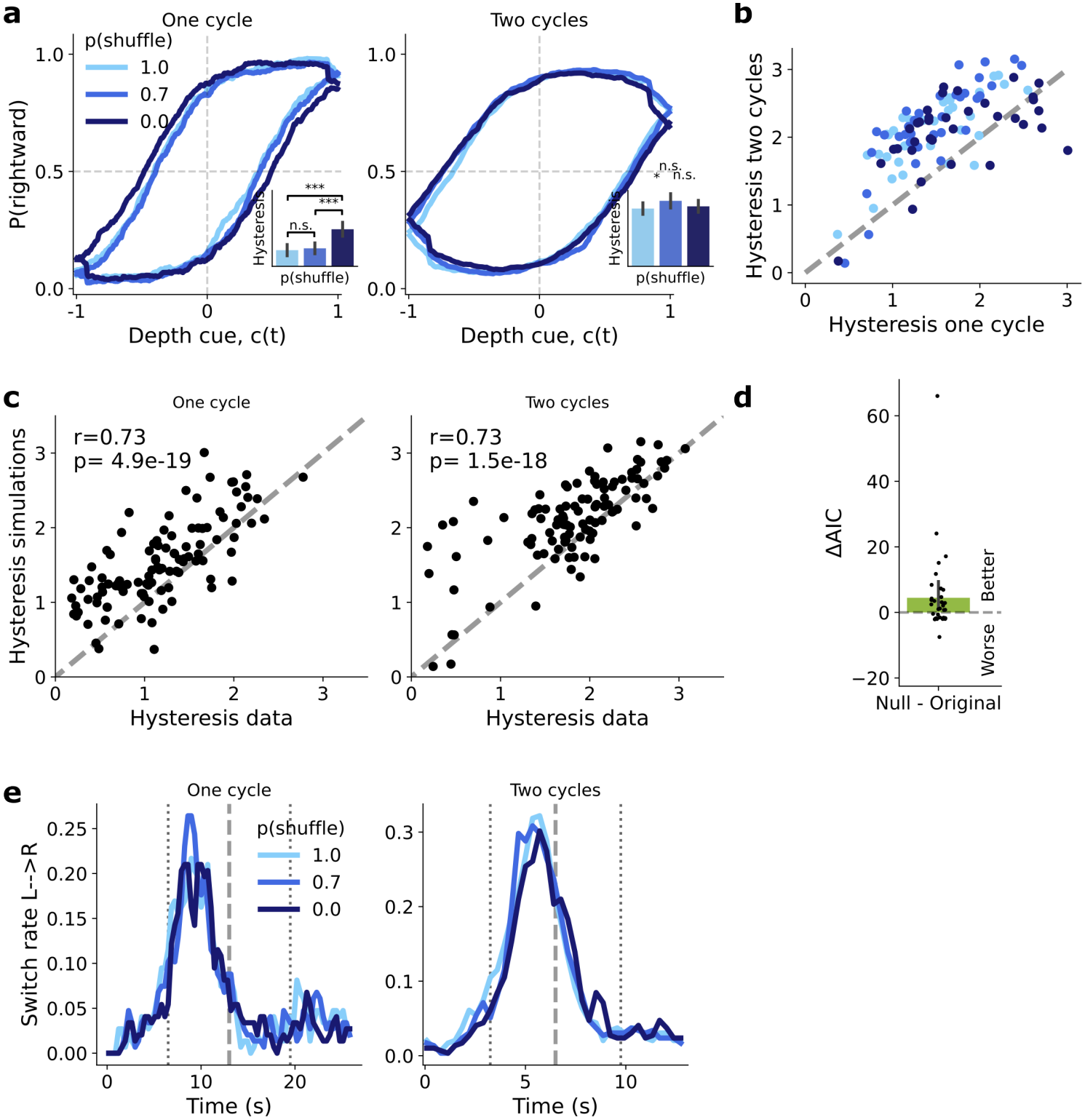
Hysteresis in model simulations. **a**. Proportion of rightward responses vs depth cue *c*(*t*) conditioned on shuffling, for one-cycle periodic stimulus (left) and two cycles (right). Same structure as Fig. 4c. Note that, as for participants, there is no significant difference in the hysteresis effect in two-cycle sequences despite the larger coupling parameter *J* (*s*) in the null *p*(*shuffle*) condition. This shows that this metric is not as sensitive as the switch rate (panel e). **b**. Hysteresis for one cycle vs hysteresis for two cycle trials. Hysteresis for two cycles was almost always larger than for one cycle. **c**. Hysteresis of simulations vs data, for one cycle (left) and two cycle (right) trials. Each dot is a participant and shuffling value. **d**. Comparison with null model, difference in Akaike Information Criterion (AIC) between the null model and the original model. AIC was significantly lower for the original model, (paired t-test across participants *p* = 0.041. **e**. Same as Supp Fig 3c, for model simulations.

**Supplementary Figure 5.**
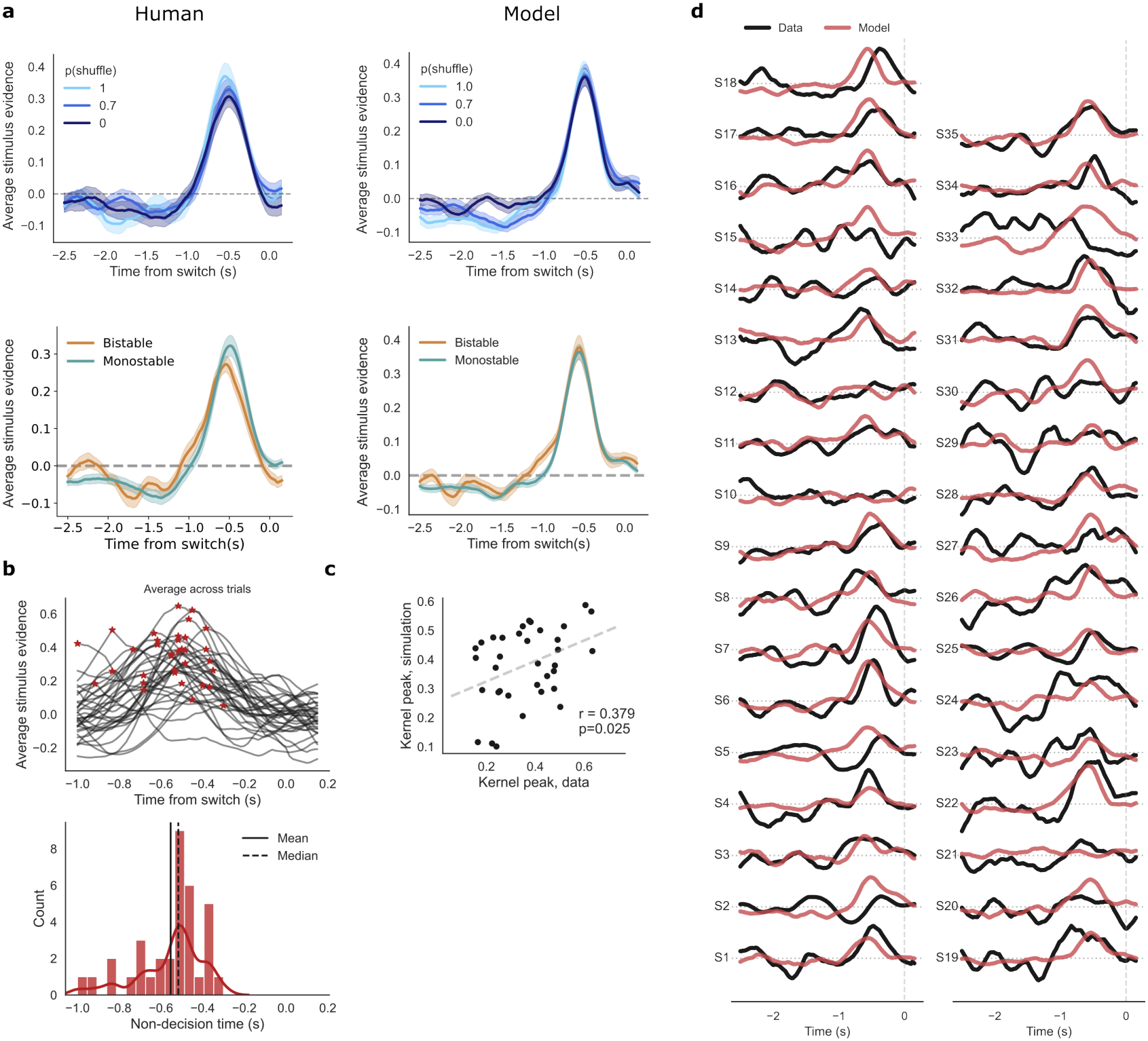
Stochastic evidence trials, psychophysical kernels for data and model. **a**. Psychophysical kernels for stochastic evidence trials. Left: data, right: model. Top: conditioned on shuffling proportion. Bottom: conditioned on dynamical regime classified through model parameters fitted on the periodic evidence trials. **b**. Non-decision time (NDT) computation. For each subject, we find the maximum of its kernel averaged across trials (top, marked by red star), and then take the NDT as the latency between the peak and the switch. Bottom: distribution of non-decision time across participants. **c**. Average kernel peak comparison between data and model predictions. We report Pearson’s correlation and its *p*-value. **d**. Individual kernels, data (black) and model (red).

**Supplementary Figure 6.**
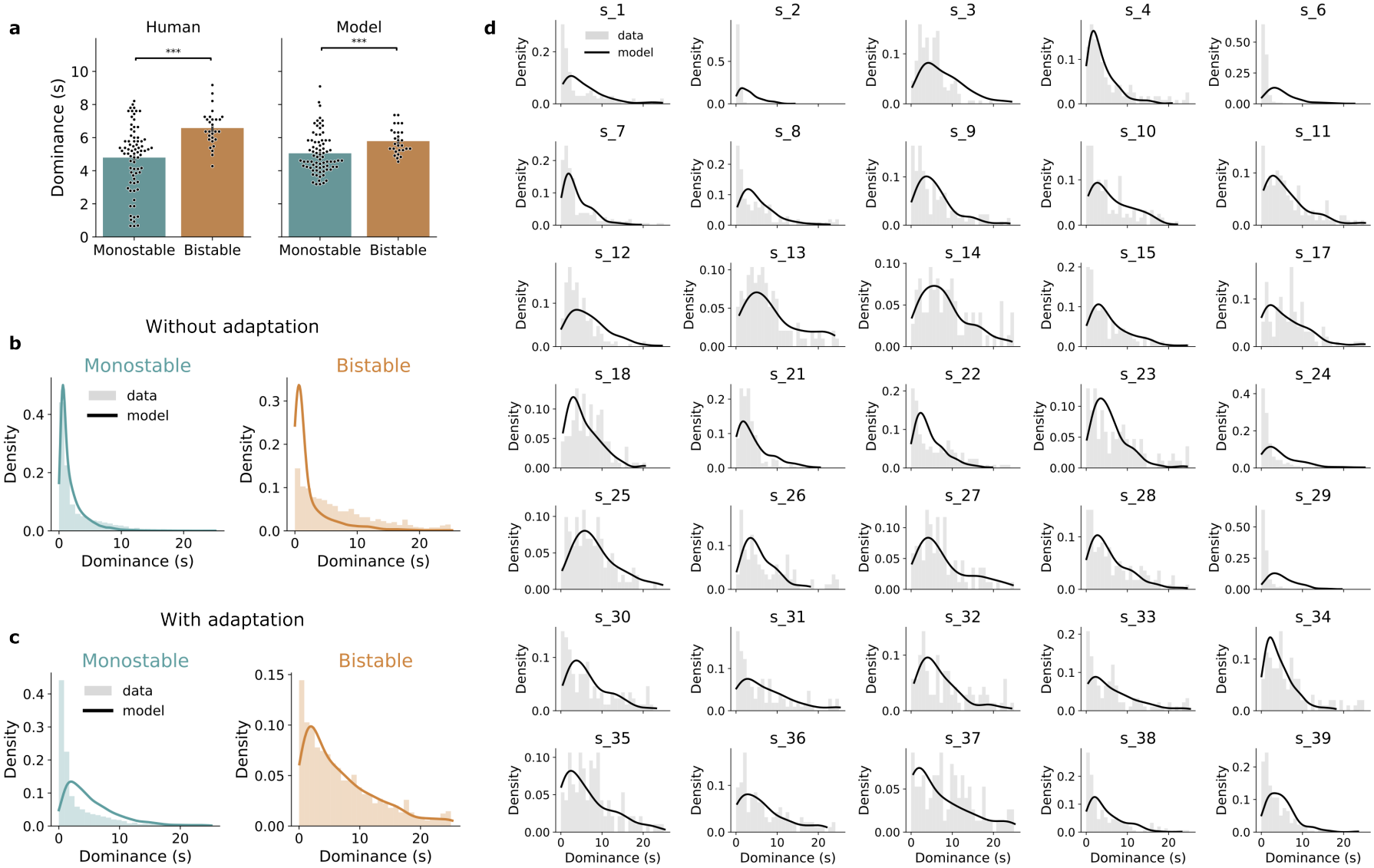
Stochastic evidence trials, dominance distributions. **a**. Dominance durations for each dynamical regime in stochastic evidence trials, for experimental data (left) and model (right). **b-c**. Dominance durations distributions for trials classified as corresponding to the Monostable (left) and Bistable (right) regimes, for data (bars) and model (line). Original model without adaptation (**b**) and with adaptation (**c**) (see Methods). **d**. Individual subject dominance distributions, for data (bars) and model with adaptation (line).

**Supplementary Figure 7.**
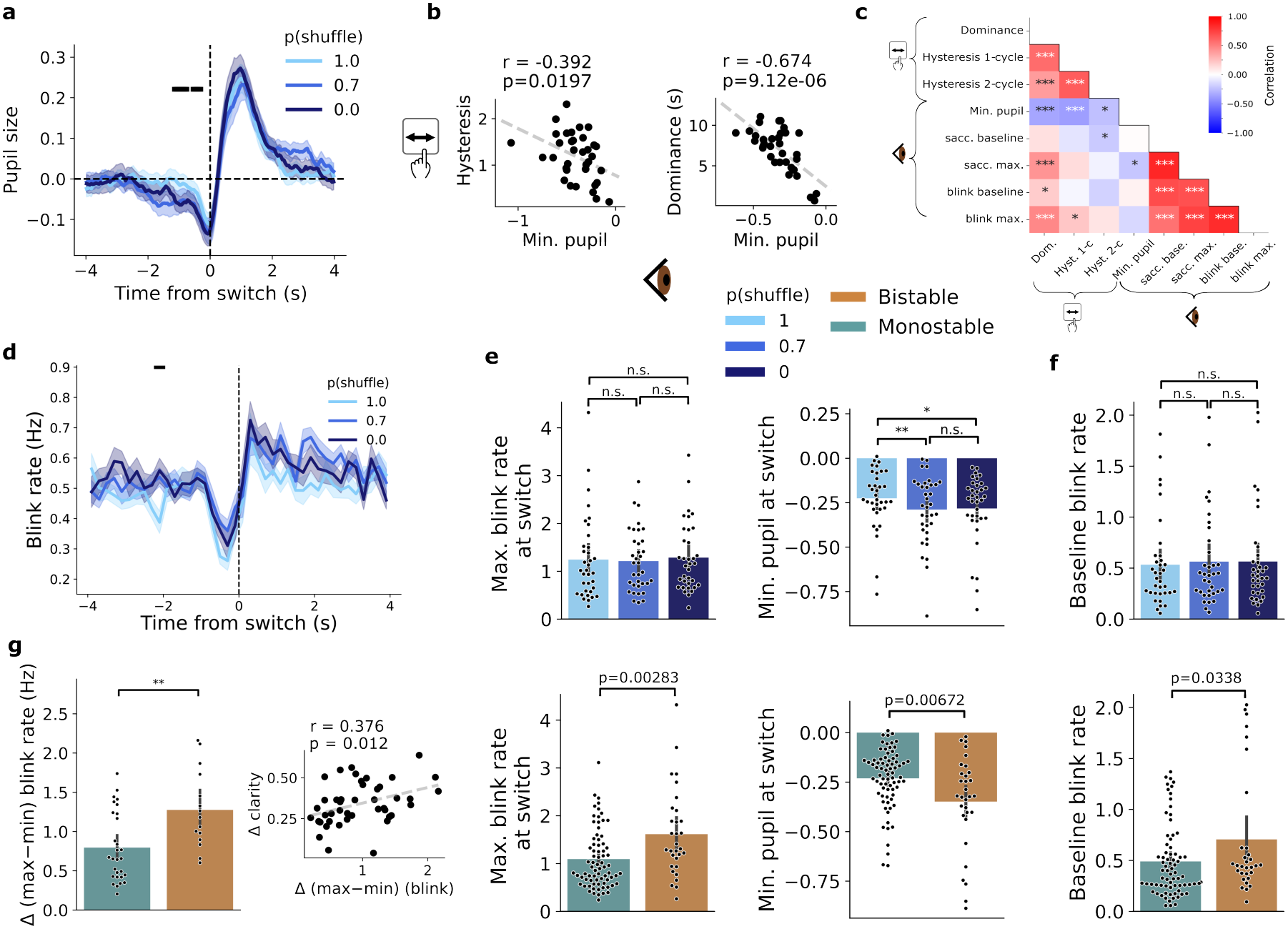
Eye-tracker measurements. **a**. Dynamics of pupil size (z-scored) aligned at the time of switch, conditioned on shuffle. **b**. Per-subject hysteresis and dominance durations correlations with pupil constriction at switch. **c**. Correlation matrix between eye-tracking and behavioral magnitudes. Stars indicate significance of the correlation (^*^: *p <* 0.05, ^**^: *p <* 0.01, ^***^: *p <* 0.001). **d**. Blink rate (in Hz) aligned at the time of switch, conditioned on shuffling proportion. **e**. Top: maximum blink rate (left) and minimum pupil (right) at response switch. Top: conditioned on shuffle. Bottom: conditioned on dynamical regime, classified using the model fitted to periodic evidence trials. **f**. Same as **e** but with baseline blink rate (taken across trial). **g**. Left: Difference between maximum and minimum blink rate around switch, for the different predicted regimes. Right: Correlation of such difference with the same difference for the model predicted perceptual clarity.

**Supplementary Figure 8.**
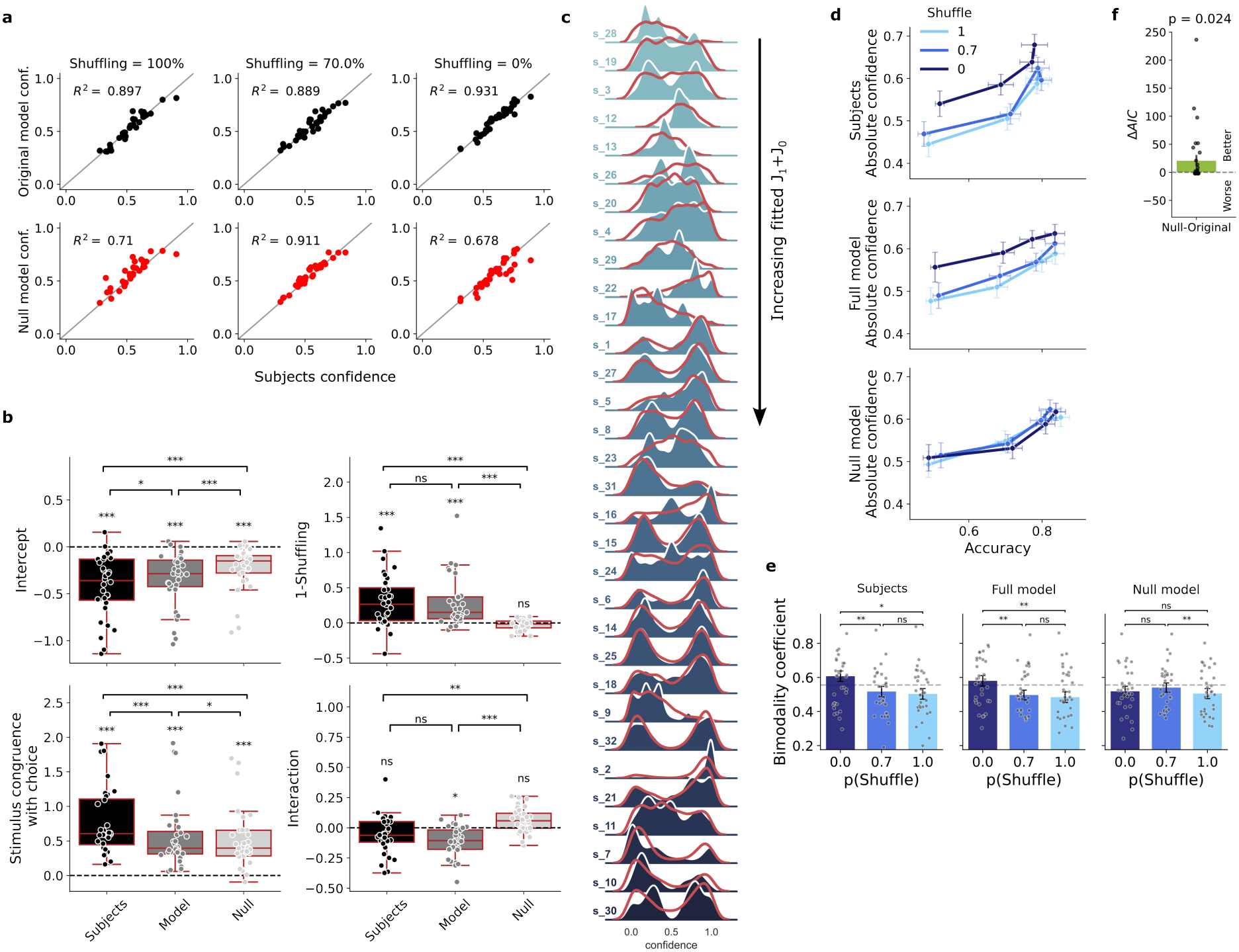
Confidence fits. **a**. Individual subject average confidence for each shuffling condition, model vs data. Top: original model. Bottom: null model. We report *R*^2^ for both models. **b**. Individual subject weights from a linear mixed regression of absolute confidence on (1 *− p*(Shuffle)), stimulus congruence with each trial’s choice, and their interaction; fit with random slopes per subject. Here we report the results for experimental data and simulated data from either the original or null model. Stars indicate the significance of each fixed-effect weight (Wald test of *β* ≠ 0 from the mixed model); and brackets the significance of a paired *t*-test comparing weights: ^***^: *p <* 0.001, ^**^: *p <* 0.01, ^*^: *p <* 0.05. **c**. Data distributions (blue) and fitted model distributions (red). Participants have been sorted according to fitted *J* = *J*_0_ + *J*_1_, corresponding to the coupling parameter for completely shuffled stimuli, from lowest to highest. **d**. Mean absolute confidence vs mean accuracy – i.e. given by the direction of the depth cue, random in case of null evidence –, for every stimulus strength, conditioned on shuffling proportion, and averaged across participants. Top: data, middle: model, bottom: null model. Horizontal and vertical error bars: s.e.m. **e**. Sarle’s bimodality coefficient (Eq. (14)) of confidence reports in stimuli with null sensory evidence (*c* = 0) depending on shuffling, for experimental data (Left), simulations of the full model (Middle) and null model (Right). Bars indicate median across subjects. Stars indicate significance of a paired t-test: ^***^: *p <* 0.001, ^**^: *p <* 0.01, ^*^: *p <* 0.05. **f**. Comparison with null model, difference in Akaike Information Criterion (AIC) between the null model and the original model.

**Supplementary Figure 9.**
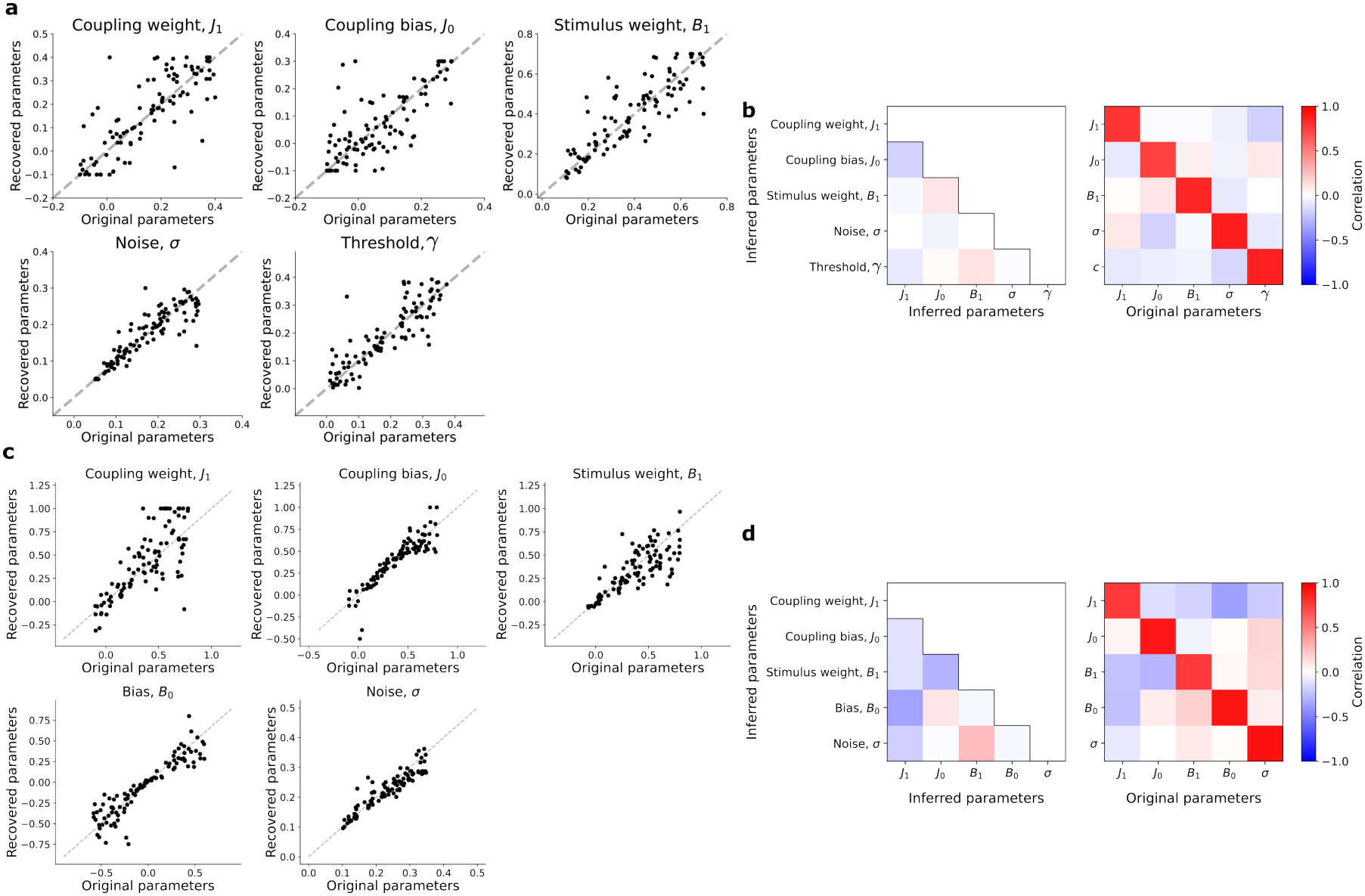
Parameter recovery analysis for both fitted models. For each experiment setup, we drew 100 random sets of parameters, and simulated the behavior of the model on either experiment 1 or 2 for each set of parameters. For each simulated the dataset, we then inferred the parameters with our fitting procedures and compared with the original parameter values. **a-b**. Simulating and fitting on periodic evidence trials from Experiment 1 (button press switches). Scatter plot of recovered vs original parameters (**a**) and parameter recovery matrix displaying the Pearson correlations between all parameters in the original and recovered set. (**b**). **c-d**. Same as **a-b** but for Experiment 2 (confidence reports).

**Supplementary Figure 10.**
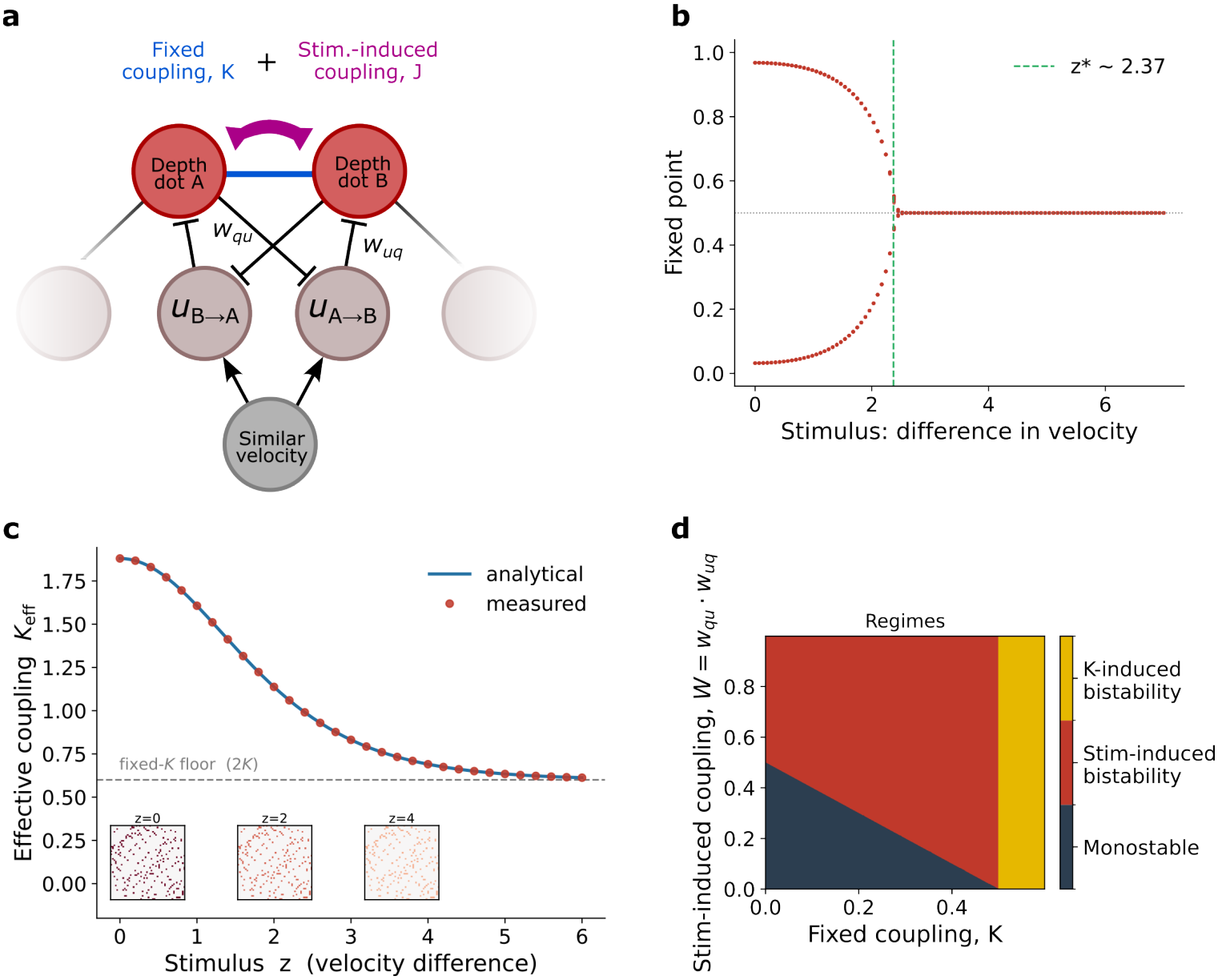
RNN with auxiliary variables expresses stimulus induced coupling. **a**. Architecture of the Recurrent Neural Network. **b**. Fixed point analysis of the network, depending on the stimulus input |*z*| (keeping other parameters fixed). A pitchfork bifurcation is present at *z*^*⋆*^ = *−*2.37. **c**. Effective coupling vs. input stimulus, computed analytically and numerically. Insets: Example matrices of connectivity depending on the stimulus. Dashed line represents the fixed coupling floor, given by 2*K*. **d**. Regime matrix, depending on the fixed coupling *K* and the stimulus induced coupling *J*. We find a bistable regime induced by the fixed-coupling alone (yellow), a bistable regime induced by both a fixed magnitude and a stimulus dependent one (orange), and a monostable regime (dark gray).

**Supplementary Figure 11.**
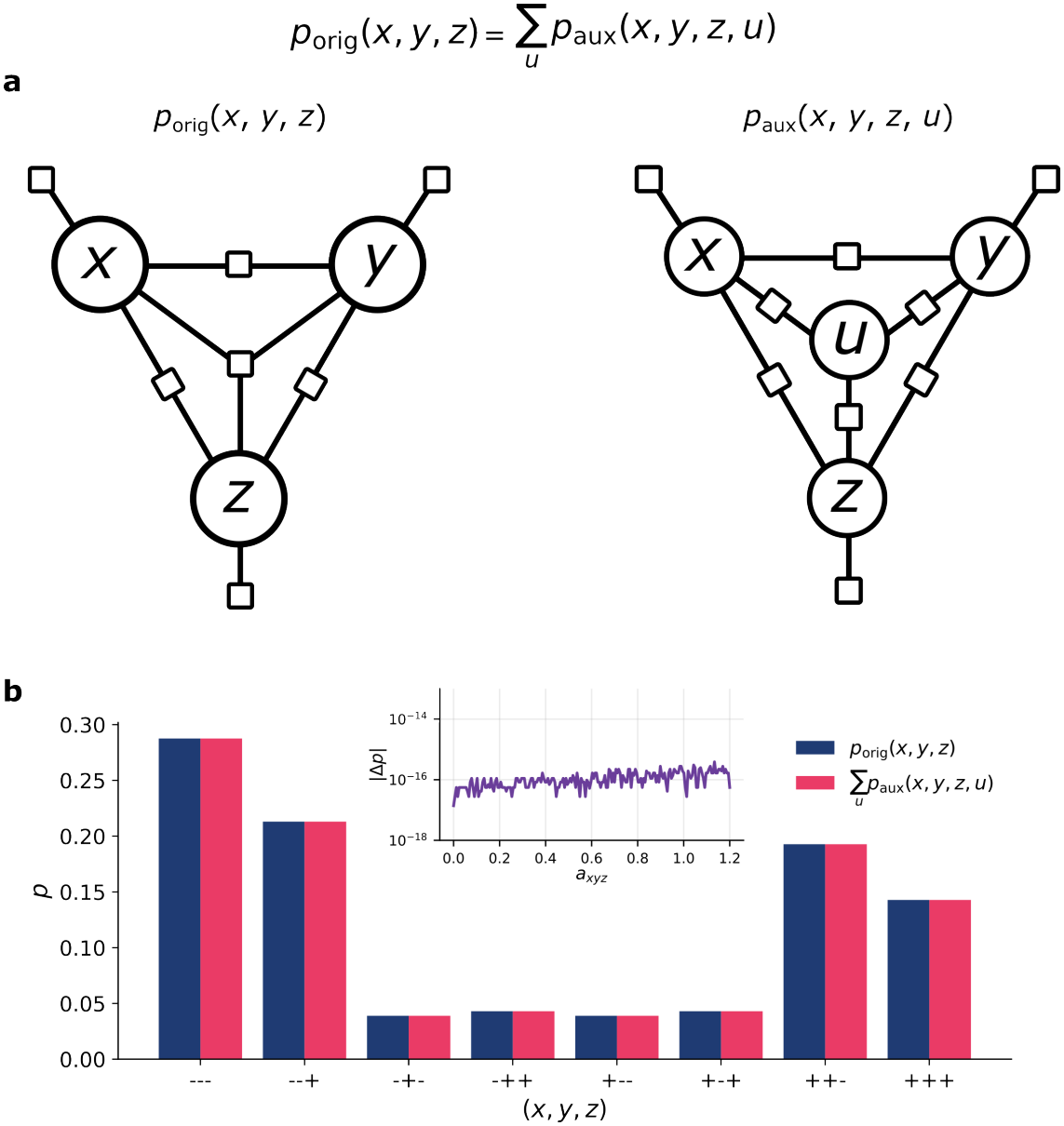
A pairwise PGM with auxiliary variables reproduces the effect of triple-wise interactions. **a**. Original triple-wise PGM (left) and pairwise PGM with auxiliary variable u (right). **b**. Example joint probability mass function for a certain configuration of parameters. Inset: absolute difference of probabilities vs the triple-wise weight *a*_*xyz*_ of the original PGM. The pairwise PGM with auxiliary variables matches the original probability.

**Supplementary Figure 12.**
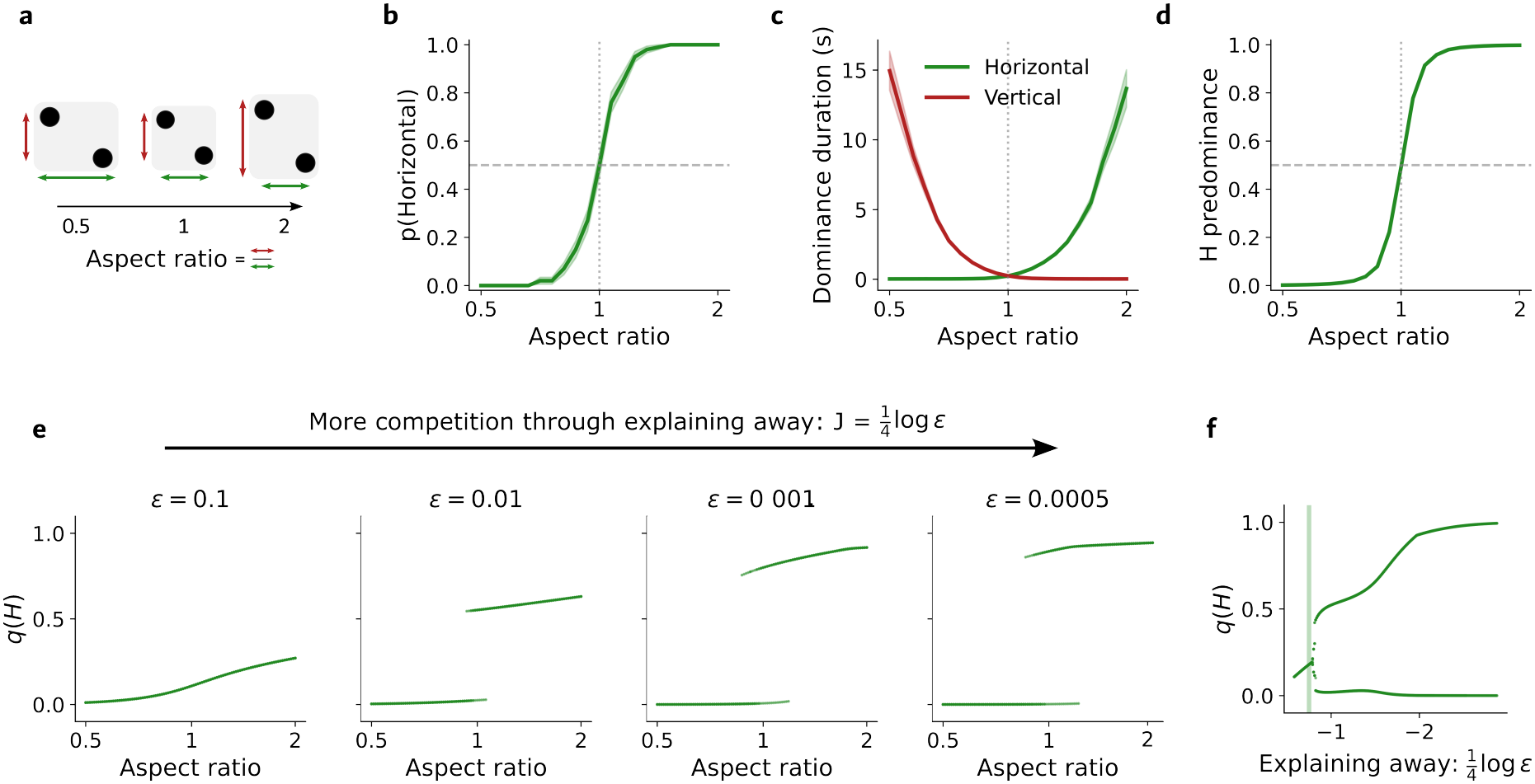
Ambiguous quartet model. Our model reproduces the characteristic dependence of the ambiguous motion quartet on aspect ratio (Hock et al., 1993, 1997), capturing how stimulus geometry shapes the probability, dominance durations, and predominance of the horizontal (*H*) versus vertical (*V*) motion percept. **a**. Aspect ratio is defined as the ratio between the vertical over the horizontal size of the stimulus. **b**. Probability of horizontal movement percept (*p*(*H*)) against the aspect ratio. For each aspect ratio we simulated 200 trials of 5 s and looked at whether *q*(*H*) *>* 0.5 at the end of each trial. For the simulations in **b-d**, we used *ε* = 0.001. **c**. Dominance duration against the aspect ratio, for both vertical and horizontal percepts. For each aspect ratio we simulated 10 trials of 240s. **d**. Predominance of *H* percept, defined as the ratio between the total time perceiving *H* against the total time of the simulation. Same trials as panel **c. e**. Horizontal percept fixed points, *q*(*H*), against aspect ratio. Each column changes the *ε* of the simulations, which determines the level of stimulus-induced coupling. Dots correspond to 10 simulations per aspect ratio value, with random initial conditions. Bistability appears when the *ε* is small enough, and mainly for aspect ratio close to 1 (equal likelihood for both interpretations). **f**. Fixed points of the horizontal *q*(*H*) against coupling parameter 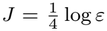 (see Methods), for aspect ratio = 1. Dots correspond to 10 simulations per *ε* value, with random initial conditions. Note the bifurcation at *J ≈ −*0.5.

