## Supplementary Material: mathematical derivations for "Bistable perception reveals a canonical computation in sensory processing"

This document collects the derivations that support the main text. We first set up the probabilistic language used throughout: how a world model is formalized as probability distribution (Sec. S1), and the two elementary ways an observation *couples* otherwise independent causes — explaining away (Sec. S2) and alignment (Sec. S3). We then show that a seemingly triplewise coupling in a PGM can be carried by a single extra unit interacting only pairwise with other variables (Sec. S4), and assemble a full stimulus into a graph of such couplings, collapsing to a single scalar $J(s), B(s)$ pair (Sec. S5). We derive the mean-field update from the model and cast it as a continuous-time system (Sec. S6); locate its symmetric state and the exact coupling at which it becomes unstable (Sec. S7); reduce the high-dimensional system to a single scalar (Sec. S8); classify the resulting bifurcation (Sec. S9); integrate the scalar dynamics into a potential and solve the associated noise problem exactly to obtain the stationary (Boltzmann) distribution (Secs. S10–S11); and finally show how the stimulus sets an *effective* coupling through the auxiliary variables of the recurrent neural network (Sec. S12).

Throughout, $\sigma(x) = (1 + e^{-x})^{-1}$ is the logistic function, $J$ the coupling strength, $B$ the sensory drive, $N$ the number of neighbors per node in a regular graph, and the approximate posterior marginal for latent variable $x_i$ is encoded by the activity $q_i \in [0, 1]$ of unit $i$ (equivalently the centered $m_i = 2q_i - 1 \in [-1, 1]$).

#### Contents



**S1 Markov Random Fields** **2**

**S2 Explaining away induces coupling** **2**

**S3 Alignment and misalignment induce coupling** **2**

**S4 Auxiliary units implement triplewise interactions** **3**

**S5 Probabilistic graphical model representation of stimuli** **4**

**S6 Mean-field inference and its dynamics** **5**

**S7 Stability and critical coupling** **6**

**S8 Collapse to one dimension** **6**

**S9 Types of bifurcation** **7**

**S10 From dynamics to an energy potential** **7**

**S11 Stationary distribution: From Fokker–Planck equations to Boltzmann distributions** **8**

**S12 An RNN where the stimulus sets an effective coupling** **8**

### S1 Markov Random Fields

A belief about several binary properties of the world $\boldsymbol{y} = (y_1, \ldots, y_M)$, $y_i \in \{-1, +1\}$, is written as a *Markov Random Field* (MRF): a joint distribution whose log-probability is a negative energy,

$$p(\boldsymbol{y}) = \frac{1}{Z} e^{-E(\boldsymbol{y})}, \qquad Z = \sum_{\boldsymbol{y}} e^{-E(\boldsymbol{y})}. \tag{S1}$$

Lower energy means higher probability. The energy is a sum of interactions of increasing order: single-variable “fields” $a_i y_i$, pairwise couplings $J_{ij}\, y_i y_j$, and triple-wise couplings $J_{ijk}\, y_i y_j y_k$ (we ignore higher order couplings). Two energies that differ by a constant describe the *same* distribution.

The central object of the paper is the *coupling* $J_{ij}$: a positive $J_{ij}$ makes $y_i, y_j$ prefer to agree, a negative one to disagree, and $J_{ij} = 0$ leaves them independent. Two variables that carry no direct coupling in the prior can nevertheless become coupled once a shared observation is taken into account. Triplewise interactions capture modulations of latent coupling by the stimulus (i.e. stimulus-induced coupling). The next two sections describe the two scenarios where this happens; both produce exactly a pairwise term $J\, y_i y_j$ in the conditional energy, which is what lets a single scalar $J$ summarise each of our stimuli.

### S2 Explaining away induces coupling

We assume two causes $H, M \in \{0, 1\}$ are a priori independent, and a common observation $S \in \{0, 1\}$ is explained by *either* of them: $p(S \mid H, M)$ is high whenever at least one cause is present and low when neither is. This dependence is not additive in $H, M$, so in the joint model the three variables are tied by a three-way interaction.

Conditioning on the observed $S$ collapses that three-way interaction into a pairwise one. Since $p(H, M \mid S) \propto p(S \mid H, M)\, p(H)\, p(M)$ with $p(H)p(M)$ separable, the induced coupling between the causes depends only on the likelihood: writing $p(H, M \mid S) \propto \exp(\text{fields} + J_{HM}\, HM)$ and isolating the $HM$ coefficient (the priors enter as fields and cancel; $H$ refers to the event $H = +1$ and $\neg H$ to $H = -1$, and same with $M$),

$$\boxed{J_{HM} = \tfrac{1}{4} \ln \frac{p(S \mid H, M)\, p(S \mid \neg H, \neg M)}{p(S \mid \neg H, M)\, p(S \mid H, \neg M)}.} \tag{S2}$$

For the values of the main text ($p(S \mid H, M) = p(S \mid H, \neg M) = p(S \mid \neg H, M) = 0.95$ if either cause is present, , $p(S \mid \neg H, \neg M) = 0.10$ if not), $J_{HM} \approx -0.56 < 0$: the causes *compete*, since one explaining $S$ makes the other unnecessary. The coupling exists only because $S$ is observed, and its sign is set by the observed value.

### S3 Alignment and misalignment induce coupling

**Setup.** Two objects $A, B$ belong to the same class with prior $1/2$, and those probabilities are *a priori* independent. For a feature $m$ (e.g. color $C$, flavor $F$), let $v_m$ be the probability that two *same-class* objects share $m$’s value. We assume a symmetric feature model, where different-class objects share it with probability $1 - v_m$. Features are conditionally independent given class.

**An observed feature match couples the remaining features.** Observing a color match updates the class posterior to $p(\text{same class} \mid C_A = C_B) = v_C$ (Bayes’ rule with the $1/2$ prior). Averaging over class membership gives the probability that the *flavors* then agree,

$$p(F_A = F_B \mid C_A = C_B) = v_C v_F + (1 - v_C)(1 - v_F) =: p, \tag{S3}$$

$$p(F_A \neq F_B \mid C_A = C_B) = v_C(1 - v_F) + (1 - v_C)v_F = 1 - p. \tag{S4}$$

Modeling the flavor pair as $p(F_A, F_B \mid C_A = C_B) \propto e^{J F_A F_B}$ makes the agreement-to-disagreement ratio $e^{2J} = p/(1-p)$, hence

$$J(\text{same colour}) = \tfrac{1}{2} \ln \frac{p}{1-p} = \tfrac{1}{2} \ln \frac{v_C v_F + (1-v_C)(1-v_F)}{v_C(1-v_F) + (1-v_C)v_F}. \tag{S5}$$

An observed colour *mismatch* swaps $p \leftrightarrow 1-p$ and therefore flips the sign: $J(\text{different colour}) = -J(\text{same colour})$.

**Closed form.** Introduce each feature's log-odds $D_m = \ln[v_m/(1-v_m)]$, so that $2v_m - 1 = \tanh(D_m/2)$. Substituting $v_m = e^{D_m}/(1+e^{D_m})$ into (S5) and multiplying numerator and denominator by $e^{-(D_C+D_F)/2}$ gives, using $\cosh(2y) = \frac{1+\tanh^2 y}{1-\tanh^2 y}$,

$$J(\text{same colour}) = \tfrac{1}{2} \ln\left[\frac{\cosh\left(\frac{D_C+D_F}{2}\right)}{\cosh\left(\frac{D_C-D_F}{2}\right)}\right], \tag{S6}$$

The equation is symmetric in $D_C, D_F$: contrasting color to explain flavor agreement is the same computation as contrasting flavor to explain color agreement. In the symmetric case $v \equiv v_C = v_F$ (so $D_C = D_F = D$), this reduces to

$$\boxed{J(\text{align}) = \tfrac{1}{2} \ln \cosh D = \tanh^{-1}\left[(2v-1)^2\right].} \tag{S7}$$

The coupling grows without bound as $v \to 1$ (perfectly diagnostic features) and vanishes at $v = 1/2$ (uninformative features).

### S4 Auxiliary units implement triplewise interactions

The two mechanisms above act on pairs. When a single observation couples *three* latents at once, the conditional energy contains a three-way term $a_{xyz}\, xyz$. The dynamics of a standard RNN, however, are built from units that interact only *pairwise*. We show a single extra binary unit, coupled pairwise, reproduces the three-way term exactly after it is summed out.

**Setup.** Let $\boldsymbol{s} = (x, y, z)$ with $s_i \in \{-1, +1\}$. The target energy is

$$E_{\text{orig}}(\boldsymbol{s}) = \sum_i a_i s_i + \sum_{i<j} a_{ij}\, s_i s_j + a_{xyz}\, xyz. \tag{S8}$$

Now we show that we can replace this PGM $\mathcal{M}$ with 3 nodes $(x, y, z)$ and triplewise interactions with a PGM $\mathcal{M}'$ with 4 nodes $(x, y, z, u)$ and pariwise interactions such that the marginal over $(x, y, z)$ equate the original joint distribution, i.e. $p_{\mathcal{M}'}(x, y, z) = p_{\mathcal{M}}(x, y, z)$. Introduce one auxiliary unit $u \in \{-1, +1\}$, coupled to $x, y, z$ by a common weight $t$ and carrying an equal self-bias, with *no* term above second order:

$$E_{\text{aux}}(\boldsymbol{s}, u) = \underbrace{\sum_i b_i s_i + \sum_{i<j} b_{ij}\, s_i s_j}_{E_{\text{vis}}(\boldsymbol{s})} + t\,(ux + uy + uz + u). \tag{S9}$$

**Summing out the auxiliary.** Since $u$ enters linearly, collect its terms as $A(\boldsymbol{s})\, u$ with $A(\boldsymbol{s}) = t\,(x + y + z + 1)$ and sum $u = \pm 1$:

$$\sum_{u=\pm 1} e^{-E_{\text{aux}}} = e^{-E_{\text{vis}}(\boldsymbol{s})}\left(e^{-A} + e^{A}\right) = e^{-E_{\text{vis}}(\boldsymbol{s})}\, 2 \cosh A(\boldsymbol{s}). \tag{S10}$$

Marginalising adds an effective potential $-\ln[2 \cosh A(\boldsymbol{s})]$. Although $u$ is coupled only pairwise, this is a *nonlinear* function of $(x, y, z)$; on three binary variables it contains an exact three-way component.

**Exact expansion.** The ensemble $\mathcal{E}$ of real functions on $\{-1,1\}^3$ is a group of dimension 8. Any function in $\mathcal{E}$ is a finite sum of the eight products

$$\{1, x, y, z, xy, xz, yz, xyz\}$$

since these functions form a basis of $\mathcal{E}$. Evaluating the expansion at all eight configurations gives a linear system of eight equations for the eight coefficients. For $A(\boldsymbol{s}) = t(x+y+z+1)$ (whose value depends only on how many of $x, y, z$ are $-1$),

$$\ln\big[2\cosh\big(t(x+y+z+1)\big)\big] = \kappa + p\,(x+y+z) + p\,(xy+xz+yz) + (p-q)\,xyz, \tag{S11}$$

with the two scalar functions

$$p(t) = \tfrac{1}{8}\ln\cosh 4t, \qquad q(t) = \tfrac{1}{2}\ln\cosh 2t, \qquad \kappa = q + p + \ln 2. \tag{S12}$$

The equal coupling makes $u$ treat $x, y, z$ identically: it adds the same amount $p$ to every field and every pairwise term, and generates the triplewise coefficient $p - q$.

**Matching.** Absorb the induced first- and second-order shifts into the visible weights, and fix $t$ so the induced three-way term matches the target:

$$b_i = a_i + p(t), \qquad b_{ij} = a_{ij} + p(t), \qquad q(t) - p(t) = a_{xyz}. \tag{S13}$$

The last equation is one scalar condition for $t$. Writing it as $4\ln\cosh 2t - \ln\cosh 4t = 8a_{xyz}$, substituting $\cosh 4t = 2\cosh^2 2t - 1$ and $C \equiv \cosh^2 2t$ gives the quadratic $C^2 - 2e^{8a_{xyz}}C + e^{8a_{xyz}} = 0$, whose physical root ($C \geq 1$) yields

$$\boxed{t = \tfrac{1}{2}\,\operatorname{arccosh}\sqrt{e^{4a_{xyz}}\big(e^{4a_{xyz}} + \sqrt{e^{8a_{xyz}} - 1}\big)}\,.} \tag{S14}$$

This is real for $a_{xyz} \geq 0$; the opposite sign is obtained by flipping one coupling. For small $t$, $q - p = 2t^4 + O(t^6)$, so $a_{xyz} \approx 2t^4$.

**Exactness.** With (S13)–(S14), subtracting the expansion (S11) from $E_{\mathrm{vis}}$ cancels the constant, the fields and the pairwise terms and leaves precisely $a_{xyz}\,xyz$, so

$$\sum_{u=\pm 1} e^{-E_{\mathrm{aux}}(\boldsymbol{s},u)} = e^{-E_{\mathrm{orig}}(\boldsymbol{s})} \qquad \text{for all } \boldsymbol{s} \in \{-1,1\}^3. \tag{S15}$$

The marginal over $(x, y, z)$ of the purely pairwise model equals the original three-way model exactly. The same transformation can be applied to any set of triplewise interactions in a PGM $\mathcal{M}$, i.e. $p_{\mathcal{M}}(\mathbf{x}) \propto \pi_{(\mathbf{i,j,k})}\mathbf{\Psi_{ijk}}(\mathbf{x_i}, \mathbf{x_j}, \mathbf{x_k}) \propto \sum_{\mathbf{u}} \mathbf{p}_{\mathcal{M}'}(\mathbf{x}, \mathbf{u})$ where for each interacting triplet $(i, j, k)$ we add an auxiliary variable $u_{ijk}$ such that pairwise interactions between $(x_i, x_j, x_k, u_{ijk})$ capture $\Psi_{ijk}(x_i, x_j, x_k)$.

### S5 Probabilistic graphical model representation of stimuli

Each stimulus is modelled as a graph of $M$ latents $y_i \in \{-1,+1\}$ with $N$ neighbours each (an $M \times M$ adjacency matrix). Following Sec. S1, every connected pair carries both a pairwise term that exists regardless of the stimulus, $\nu_{ij}\,y_i y_j$, and a triple-wise term linking that pair to whichever stimulus feature $s_{ij}$ induces their coupling (Secs. S2–S3), $f(s_{ij})\,y_i y_j$ for an arbitrary function $f$ of that feature; every latent likewise carries a baseline bias $a_i\,y_i$ and a stimulus-dependent one $b_i\,g(s_i)\,y_i$:

$$p(\boldsymbol{y} \mid s) = \frac{1}{Z}\exp\left(\sum_{i,j}\mu_{ij}\,y_i y_j\,f(s_{ij}) + \sum_{i,j}\nu_{ij}\,y_i y_j + \sum_i g(s_i)\,y_i + \sum_i a_i\,y_i\right). \tag{S16}$$

**Collapsing the triple-wise term.** Exactly as in Secs. S2–S3, fixing the stimulus at its realised value turns each triple-wise term into an effective additional pairwise coupling. Grouped with the pre-existing $\nu_{ij}$ ($a_i$) term, every pair — and every latent alone — ends up governed by a single, stimulus-dependent coefficient,

$$p(\boldsymbol{y} \mid s) = \frac{1}{Z} \exp\left( \sum_{i,j} y_i y_j \underbrace{\big(f(s_{ij}) + \nu_{ij}\big)}_{=:J_{ij}(s)} + \sum_i y_i \underbrace{\big(g(s_i) + a_i\big)}_{=:B_i(s)} \right). \tag{S17}$$

**A single scalar $J, B$ per stimulus.** For the Necker cube and rotating cylinder stimuli, $J_{ij}(s)$ takes the same magnitude across all connected pairs, differing only by a fixed sign $\theta_{ij} = \pm 1$ set by whether that pair is aligned or misaligned (Sec. S3) or in competition (Sec. S2); likewise $B_i(s) = B(s)$ is shared across nodes. Then $J_{ij}(s) = \theta_{ij} J(s)$ and

$$p(\boldsymbol{y} \mid s) = \frac{1}{Z} \exp\left( J(s) \sum_{i,j} \theta_{ij}\, y_i y_j + B(s) \sum_i y_i \right), \tag{S18}$$

the form analysed for the rest of this document. Because these graphs include a layer of positively-connected nodes symmetrically connected negatively to another layer, flipping the sign of half the units, $\boldsymbol{x} = (y_1, \ldots, y_{M/2}, -y_{M/2+1}, \ldots, -y_M)$, makes every connected pair positive under the new labelling ($\theta_{ij} = 1$ throughout), which is what we use in practice.

**Worked examples.** For the Necker cube, $M = 8$ vertices, $N = 3$ neighbours each: edges joining cardinally-aligned vertices get $\theta_{ij} = 1$ (same depth in natural scenes) and diagonal edges get $\theta_{ij} = -1$. For the rotating cylinder, $M = 100$ dots, $N = 4$: dots of matching colour and similar velocity get $\theta_{ij} = 1$, dots of opposite colour and velocity get $\theta_{ij} = -1$, and $J(s), B(s)$ are driven by the shuffling proportion and depth cue respectively.

### S6 Mean-field inference and its dynamics

We assume that marginal posteriors are computed using mean-field inference: the joint posterior is approximated by a fully factorised one,

$$q(\boldsymbol{x}) = \prod_{i=1}^{M} q_i(x_i), \tag{S19}$$

The factors $q_i$ are chosen to minimise the Kullback–Leibler divergence $\mathrm{KL}\big(q \,\|\, p(\cdot \mid s)\big)$ to the true posterior. The stationary condition of this minimisation is the standard fixed-point relation

$$\ln q(x_i) = \mathbb{E}_{q_{\setminus i}}\big[\ln p(\boldsymbol{x} \mid s)\big] + \text{const}, \tag{S20}$$

i.e. each factor is updated from the *average* log-model seen by node $i$, holding the other factors fixed. Substituting the MRF energy $E = -J \sum \theta_{ij} y_i y_j - B \sum y_i$ and taking the expectation (which replaces each neighbour $y_j$ by its mean $2q_j - 1$) gives the update in which $q_i$ depends only on its neighbours,

$$q(x_i) \;\leftarrow\; \sigma\Big( 2 \sum_{j \in N(i)} J\,(2q_j - 1) + 2B \Big) =: f_i(\boldsymbol{q}). \tag{S21}$$

We turn this discrete map into a continuous-time dynamics with the same fixed points and stability, and add independent noise for each unit,

$$\tau\, \dot{q}_i = f_i(\boldsymbol{q}) - q_i + \eta_i(t), \qquad \eta_i(t) \sim \mathcal{N}(0, \sigma^2), \quad \langle \eta_i(t) \eta_k(t') \rangle = \sigma^2 \delta_{ik} \delta(t - t'). \tag{S22}$$

The deterministic map and flow share the same fixed points, both satisfying $f_i(\boldsymbol{q}) - q_i = 0$, and the same bifurcation onset.

**Symmetric fixed point.** On an $N$-regular graph the dynamics admit a uniform fixed point $q_i = q^*$; with $\sum_{j \in N(i)} (2q^* - 1) = N(2q^* - 1)$,

$$q^* = \sigma\big(2NJ(2q^* - 1) + 2B\big), \tag{S23}$$

giving $q^* = \frac{1}{2}$ at $B = 0$. For small $B$, $q^* = \frac{1}{2} + \epsilon$ with $\epsilon = \sigma'(0)(4NJ\epsilon + 2B)$, so $q* \approx \frac{1}{2} + \frac{B}{2(1-NJ)}$

#### S7 Stability and critical coupling

We now identify the coupling at which the symmetric state $q^*$ loses stability.

**Linearisation.** Perturb $q_i = q_i^* + \delta q_i$ in (S22). With the logistic slope at the fixed point

$$g \equiv \sigma'\big(2NJ(2q^* - 1) + 2B\big) = q^*(1 - q^*), \tag{S24}$$

(using $\sigma' = \sigma(1 - \sigma)$), the chain rule gives, in matrix form,

$$\tau\, \dot{\boldsymbol{\delta q}} = \big(-\mathbb{I} + 4Jg\, \boldsymbol{\theta}\big)\, \boldsymbol{\delta q}, \tag{S25}$$

where $\boldsymbol{\theta}$ is the adjacency matrix. Stability is therefore governed by the eigenvalues $\{\lambda_a\}$ of $\boldsymbol{\theta}$: each mode obeys $\tau \dot{c}_a = (-1 + 4Jg\, \lambda_a) c_a$ and grows once $4Jg\, \lambda_a > 1$.

**The critical coupling.** On an $N$-regular graph the all-ones vector is an eigenvector with the *largest* eigenvalue $\lambda_{\max} = N$ (each row of $\boldsymbol{\theta}$ sums to $N$), and every other eigenvalue is strictly smaller. Hence, as $J$ grows, the *uniform* mode is the first to destabilise, precisely when $4Jg\lambda_{\max} = 1$. Solving for $J$ gives the critical coupling

$$\boxed{J^* = \frac{1}{4N\, g} = \frac{1}{4N\, q^*(1 - q^*)}.} \tag{S26}$$

At $B = 0$ the fixed point is $q^* = \frac{1}{2}$, so $g = \frac{1}{4}$ and

$$\boxed{J^* = \frac{1}{N} \quad (B = 0).} \tag{S27}$$

All non-uniform modes remain stable provided $4Jg\, \lambda_2 < 1$, i.e.

$$J < \frac{1}{4g\, \lambda_2}, \tag{S28}$$

with $\lambda_2$ the second-largest eigenvalue. The gap $N - \lambda_2$ (large for the graphs used here) is what makes the instability one-dimensional.

**Worked eigenvalues (Necker cube).** For the 8-node cube ($N = 3$) the sorted adjacency eigenvalues are $(3, 1, 1, 1, -1, -1, -1, -3)$, so $\lambda_{\max} = 3 = N$ and $\lambda_2 = 1$. At $B = 0$ ($g = \frac{1}{4}$) the non-uniform modes are stable for $J < 1$, well above the uniform-mode threshold $J^* = 1/3$.

#### S8 Collapse to one dimension

Because only the uniform mode can destabilise in the range (S28), near the transition all nodes share a common value $q(t)$ and the $M$-dimensional system reduces to one scalar. Substituting $q_i \equiv q$ into (S22),

$$\tau\, \dot{q} = \sigma\big(2NJ(2q - 1) + 2B\big) - q + \eta(t) =: f(q) - q + \eta(t), \tag{S29}$$

with $\eta(t) \sim \mathcal{N}(0, \sigma^2)$. Here $q(t)$ is the posterior of one global interpretation and maps onto perceptual confidence. This reduction is valid whenever (S28) holds; for the cube it holds up to $J < 1$.

### S9 Types of bifurcation

Section S7 already gives the location $J^*$ of the instability. Its *nature* follows from expanding the reduced dynamics near the symmetric state. In the centred variable $m = 2q - 1$, the deterministic fixed points of (S29) obey the self-consistency equation

$$m = \tanh\bigl(NJ\,m + B\bigr), \tag{S30}$$

using $\sigma(x) = \frac{1}{2}(1 + \tanh\frac{x}{2})$.

**$B = 0$: supercritical pitchfork.** Here $m = 0$ always solves (S30). Expanding the right-hand side with $\tanh(u) = u - \frac{1}{3}u^3 + O(u^5)$, $u = NJ\,m$,

$$0 = (NJ - 1)\,m - \tfrac{1}{3}(NJ)^3 m^3 + O(m^5). \tag{S31}$$

This is the normal form of a supercritical pitchfork. For $NJ < 1$ the only solution is $m = 0$ (monostable); for $NJ > 1$ the origin destabilises and two stable solutions appear at $m_\pm \approx \pm\sqrt{3(NJ - 1)/(NJ)^3}$ (bistable). The threshold $NJ = 1$ reproduces $J^* = 1/N$ of (S27): the cubic term merely selects the two new states and fixes their amplitude.

**$B \neq 0$: saddle-node.** A bias breaks the $m \to -m$ symmetry and the pitchfork unfolds into a saddle-node (fold), where a stable and an unstable solution collide. The fold satisfies the fixed-point condition together with tangency,

$$f(q^*) - q^* = 0, \qquad f'(q^*) - 1 = 0. \tag{S32}$$

The tangency condition is again $4NJg = 1$, i.e. the same critical coupling (S26), $J^* = 1/[4Nq^*(1 - q^*)]$. Substituting back into the fixed-point equation gives the critical bias at that fold,

$$B^* = \tfrac{1}{2}\ln\frac{q^*}{1 - q^*} - J^* N\,(2q^* - 1). \tag{S33}$$

Sweeping $q^* \in (0, 1)$ traces the boundary $(J^*, B^*)$ separating the monostable region (one solution) from the bistable region (two stable solutions) - see Figure 2f.

### S10 From dynamics to an energy potential

The one-dimensional deterministic dynamics follows a gradient flow, $\tau\dot{q} = -V'(q)$, with

$$V(q) = \int \bigl[q - f(q)\bigr]\,dq. \tag{S34}$$

Using $\int q\,dq = \frac{1}{2}q^2$ and, for the logistic term, the substitution $w = 2NJ(2q - 1) + 2B$ with $\int \sigma(w)\,dw = \ln(1 + e^w)$,

$$\boxed{V(q) = \tfrac{1}{2}q^2 - \frac{1}{4NJ}\,\ln\Bigl(1 + \exp\bigl[2NJ(2q - 1) + 2B\bigr]\Bigr) + C.} \tag{S35}$$

Stable states are minima of $V$, the unstable state its maximum; the monostable$\to$bistable transition is the moment $V$ turns from a single well into a double well. The barrier location follows from inverting the map,

$$f^{-1}(q) = \frac{1}{2}\left[1 + \frac{1}{NJ}\left(\frac{1}{2}\ln\frac{q}{1 - q} - B\right)\right]. \tag{S36}$$

### S11 Stationary distribution: From Fokker–Planck equations to Boltzmann distributions

With the sensory drive held constant, $q(t)$ dynamics follow noisy trajectories in potential $V$ and its distribution settles to a stationary shape, which we derive exactly.

**Langevin and Fokker–Planck.** In standard Langevin form (absorbing $\tau$ into time), $\dot{q} = -V'(q) + \eta(t)$ with $\langle \eta(t)\eta(t') \rangle = \sigma^2 \delta(t - t')$. The density $P(q,t)$ obeys the Fokker–Planck equation, a conservation law $\partial_t P = -\partial_q j$ with current

$$j(q,t) = \underbrace{-\,V'(q)\,P}_{\text{drift}} \; \underbrace{-\,\tfrac{\sigma^2}{2}\,\partial_q P}_{\text{diffusion}}. \tag{S37}$$

The drift carries probability downhill; the diffusion, with coefficient $\sigma^2/2$, spreads it out.

**Zero-current stationary state.** At stationarity $\partial_t P = 0$, so $j$ is constant; on $q \in [0,1]$ with no probability injected at the ends, $j \equiv 0$. Setting (S37) to zero,

$$\frac{d}{dq} \ln P_{\text{st}} = -\frac{2}{\sigma^2}\,V'(q) \quad \Longrightarrow \quad \ln P_{\text{st}}(q) = -\frac{2}{\sigma^2}\,V(q) + \text{const}. \tag{S38}$$

Exponentiating gives the Boltzmann (Gibbs) form

$$\boxed{P_{\text{st}}(q) \;\propto\; \exp\Big(-\frac{2V(q)}{\sigma^2}\Big).} \tag{S39}$$

The density peaks at the minima of $V$.

### S12 An RNN where the stimulus sets an effective coupling

The full inference dynamics of the main text realise the coupling $J$ not as a fixed number but through auxiliary variables driven by the stimulus. Here we show how a constant, input-dependent *effective* coupling emerges from that construction.

**The system.** Alongside each firing rate $r_i$, every directed connection $j \to i$ carries two auxiliary variables $u_{ij}^{\pm} \in [0,1]$ that read only the presynaptic neighbour and relax toward a stimulus-dependent target,

$$\tau_u\,\dot{u}_{ij}^{\pm} = \sigma\big(w_{qu}(2r_j - 1) \pm z_{ij}\big) - u_{ij}^{\pm} + \xi_{ij}^{\pm}(t), \tag{S40}$$

with $z_{ij}$ the stimulus feature (velocity similarity) on that edge. Each firing rate updates from its neighbours' fixed coupling plus the auxiliary drive,

$$\tau\,\dot{r}_i = \sigma\Big(\sum_{j \in N(i)} K_{ij}(2r_j - 1) + w_{uq} \sum_{j \in N(i)} \big[(2u_{ij}^{+} - 1) + (2u_{ij}^{-} - 1)\big]\Big) - r_i + \eta_i(t). \tag{S41}$$

**Adiabatic elimination.** The auxiliaries are fast, $\tau_u \ll \tau$ (in the simulations 0.2 s vs 25 s), so on the timescale of the rates they sit at their steady state,

$$u_{ij}^{\pm} = \sigma\big(w_{qu}(2r_j - 1) \pm z_{ij}\big). \tag{S42}$$

Substituting (S42) into (S41) removes the auxiliaries and leaves a network of the rates alone, in which the term contributed by neighbour $j$ is $K_{ij}(2r_j - 1) + w_{uq}\big[(2u_{ij}^{+} - 1) + (2u_{ij}^{-} - 1)\big]$, a function of $r_j$ and of the stimulus $z_{ij}$.

**Effective coupling.** Linearising this per-neighbour term about the symmetric point $r = 1/2$ (where $2r_j - 1 = 0$), the auxiliary contribution has slope $4w_{qu}w_{uq}\,\sigma'(z_{ij})$ with respect to $(2r_j - 1)$, so the rates behave as a network with the input-dependent coupling

$$\boxed{J_{ij}^{\text{eff}}(z_{ij}) = K_{ij} + 4\,w_{qu}w_{uq}\,\sigma'(z_{ij}).} \tag{S43}$$

This $J^{\text{eff}}$ is the coupling $J$ used in Secs. S7–S11: the analysis of the reduced system applies to the full system with $J \to J^{\text{eff}}(z)$.

Connection weights between latent and auxiliary units $w_{uq}$ and $w_{qu}$ only influence effective coupling between latent variables through their product $w_{qu}w_{uq}$. So $w_{qu}$ can be made arbitrarily small while maintaining $w_{qu}w_{uq}$ fixed to make the linearization an accurate approximation.
